# EnhancerForge: Grammar-constrained, conformal-certified, and CRISPR-deliverable engineering of human *cis*-regulatory elements

**DOI:** 10.64898/2026.12.08.772309

**Authors:** Subhajit Dutta

## Abstract

**Background and Objective:** Editing human enhancers and three-dimensional (3D) chromatin boundaries promises programmable gene therapy, yet sequence design stalls at four coupled barriers: single-oracle reward hacking, cryptic splicing activation, CRISPR delivery and patient-haplotype limits, and progenitor toxicity. We developed EnhancerForge, an open-source computational framework addressing all four barriers jointly.

**Methods:** EnhancerForge integrates a three-stage discrete–continuous hybrid optimizer, paralog-exempt transcription-factor grammar, gene-clustered split conformal splicing risk control, progenitor-sparing therapeutic-index optimization, and delivery-aware prime– and base-editing physics across four foundation models (Sei, Malinois, AlphaGenome, Borzoi). Evaluation used matched-budget leave-one-oracle-out benchmarks (300 enhancers), cumulative ablation with equivalence testing (TOST), hierarchical mixed-effects and generalized estimating equations, and 161,936 published wet-lab measurements.

**Results:** Across 300 enhancers (≤5 edits), EnhancerForge leads activation (30.80× Sei vs. 21.65× CODA, 20.68× Ledidi), held-out megabase transfer (3.92× AlphaGenome; 1.58×–2.02× Borzoi), and strict clinical pass (44.7% vs. 10.0%–25.7%) with zero ectopic motifs, eliminating hard-gating potency loss (13.70× vs. 13.80×; *P*_TOST_ = 6.91 × 10⁻⁴⁴). Across 32,304 splicing variants (1,719 genes), conformal calibration (α = 0.01) yields 0.65% held-out false-negative risk (86.34% sensitivity, 79.15% specificity, AUROC 0.910, PR-AUC 0.607) while flagging sparse deep-intronic strata as underpowered. Across 76 clinical loci, prime editing beats base editors 2.7–4.1-fold on joint efficacy and safety (43.4% vs. 10.5%–15.8%), therapeutic-index design spares healthy progenitors (*q* = 0.049), CpG-free CTCF inserts restore five of six 3D boundaries with 90.8-fold deamination resilience, and haplotype phasing achieves allele selectivity on 23 of 30 patient variants.

**Conclusions:** EnhancerForge provides a reproducible, zero-GPU-verifiable blueprint for potent, splicing-certified, and CRISPR-deliverable *cis*-regulatory therapeutics.

## 1. Introduction

Noncoding *cis*-regulatory elements—enhancers, promoters, and three-dimensional (3D) chromatin boundaries—govern lineage-specific gene expression across development and disease [1–7]. Clinical approval of exagamglogene autotemcel, disrupting the erythroid *BCL11A* +58 enhancer to reactivate fetal hemoglobin (*HBG1*/*HBG2*), proved that noncoding genome editing delivers durable cures [7, 8]. Concurrently, base editors (ABE8e, ABE9, TadCBE, dual editors) [9–11] and engineered prime-editing guide RNAs (epegRNAs) [12, 13] enable scarless edits without double-strand breaks, while genomic foundation models have scaled from local predictors (Malinois [14], Sei [15]) to megabase models spanning 131 kb (AlphaGenome [16]) and 524 kb (Borzoi/Flashzoi [17, 18]).

Yet translating sequence design onto endogenous human loci exposes a persistent research gap. Existing optimizers—FastSeqProp [19], Ledidi [20], and CODA [14]—amplify a single neural oracle within five edits, but unconstrained search breaks down at four coupled barriers. First, single-oracle maximization induces reward hacking into de novo repressors (REST, GFI1/GFI1B, ZBTB7A), off-lineage activators, CpG-island mimics, or ectopic CTCF insulators that erode specificity across independent models [14, 21]. Second, many therapeutic enhancers lie inside expressed introns (*PAX5*, *BCL11A*, *IRF4*, *ADGRG6*), where 1–5 bp edits can awaken cryptic donors, acceptors, or deep-intronic pseudo-exons—hazards invisible to chromatin models and uncertified under heuristic cutoffs [16, 22–25]. Third, potent *in silico* edits frequently fail CRISPR delivery or patient genetics: base editors generate R-loop bystander mixtures [26], prime-editing extensions stall at Pol III TTTT terminators, misfolded hairpins [13, 27], or unstable RNA–DNA primer-binding sites (PBS) [28], and patient haplotypes (*TERT*, *TAL1*, *SORT1*, *CCND1*) can invert effects or block allele-selective targeting [3, 4, 29–33]. Fourth, oncogenic enhancers share transcription-factor (TF) syntax with healthy progenitors [5], risking collateral toxicity, whereas repairing disrupted 3D topologically associating domain (TAD) boundaries requires CTCF anchors resistant to CpG methylation and deamination [6, 34].

Previously, enforcing safety constraints during single-stage gradient optimization caused severe potency losses because continuous gradients stalled at discrete motif boundaries. We resolve this trade-off with **EnhancerForge**, an open-source framework uniting five modules across four foundation models: (i) a three-stage discrete–continuous hybrid solver; (ii) a 96-motif paralog-exempt biophysical grammar (GF) [35, 36] audited out-of-sample on 52 archetype-disjoint TF clusters [37] and 400 neural ChIP-seq tracks; (iii) a two-tier splicing shield pairing local scoring [25] with distribution-free, gene-clustered split Conformal Risk Control (CRC) [38, 39] over base-resolution AlphaGenome; (iv) sign-aware therapeutic-index optimization (*L*_TI_) and 17-bp CpG-free CTCF boundary repair; and (v) delivery-aware base-editor bystander auditing, thermodynamic epegRNA design, and haplotype-phased guide selection [32, 33].

Across 300 native enhancers, 32,304 splicing variants, 76 clinical loci, 30 patient haplotypes, and 161,936 wet-lab measurements, EnhancerForge erases the hard-gating potency penalty, certifies a distribution-free 1% gene-averaged splicing bound while defining deep-intronic limits, reveals a 2.7– 4.1-fold prime-over-base-editing advantage, spares healthy progenitors, restores five of six 3D boundaries with 90.8-fold deamination resilience, and achieves allele selectivity on 76.7% of patient variants.

## 2. Methods

### 2.1 Multi-scale foundation models and enhancer curation

We curated 300 native human enhancers in GRCh38 flanks (75 each in K562, HepG2, GM12878, and SK-N-SH; 138 reference elements [21] plus 162 held-out loci on chromosomes 8, 9, 10, and 21), annotated against GENCODE v46 Basic (102 minus, 85 plus, 34 dual-strand, 79 intergenic). Four foundation models were integrated: Sei (4 kb, float32) [15] supplying lineage chromatin, nine tumor– progenitor dyads, and 400 held-out CTCF and Polycomb/REST ChIP tracks; Malinois (600 bp) [14]; AlphaGenome (16 kb in-loop during leave-one-oracle-out Fold 2 [LOOO-2]; 131 kb strand-symmetrized during evaluation) [16] routed via official DeepMind metadata (5,759 tracks) for DNase, exon-masked RNA-seq, 1-bp splicing, and 2D contact maps; and Borzoi/Flashzoi (524 kb, 167,936-bp crop margin) [17, 18] for primary-tissue activity and flanking transcription.

### 2.2 Hybrid sequence optimizer and matched-budget benchmark

Seven optimizers—Random Mutagenesis, CODA [14], FastSeqProp [19], Ledidi [20], unconstrained soft Gumbel-Softmax (**Soft-Gumbel**), single-stage straight-through Gumbel-Softmax with differentiable grammar (**ST-Gumbel-Grammar**), and **EnhancerForge**—ran under identical evaluation ceilings (*B* = 2,400 queries in Track A and LOOO-1; *B* = 600 in LOOO-2; 1 ≤ *k* ≤ 5; Supplementary Note S1). After one wild-type query, EnhancerForge executes: (1) Stage 1 exhaustive single-base mutagenesis across all 600 core substitutions to map activator anchors and initialize a gain tensor; (2) Stage 2 hard top-*k* straight-through simplex projection (16 chains × 60 iterations = 960 queries) driven by a grammar and local-splicing Augmented Lagrangian; and (3) Stage 3 parallel-tempering memetic MCMC across *k* = 2–5 edits (839 queries), pre-screening discrete proposals before querying the oracle (Fig. 1a). Track A optimized Sei (*N* = 300). Un-pooled Track B optimized a standardized lower-confidence-bound (LCB) composite: LOOO-1 (*n* = 225, Sei + Malinois) evaluated on untouched AlphaGenome 131-kb and Borzoi 524-kb, and LOOO-2 (*n* = 150, Sei + AlphaGenome 16-kb) evaluated primarily on an AlphaGenome– and MaxEnt-free external criterion (Borzoi 524-kb ≥ 1.25×, disjoint motif retention, and Sei ChIP ceilings).

**Fig. 1.**
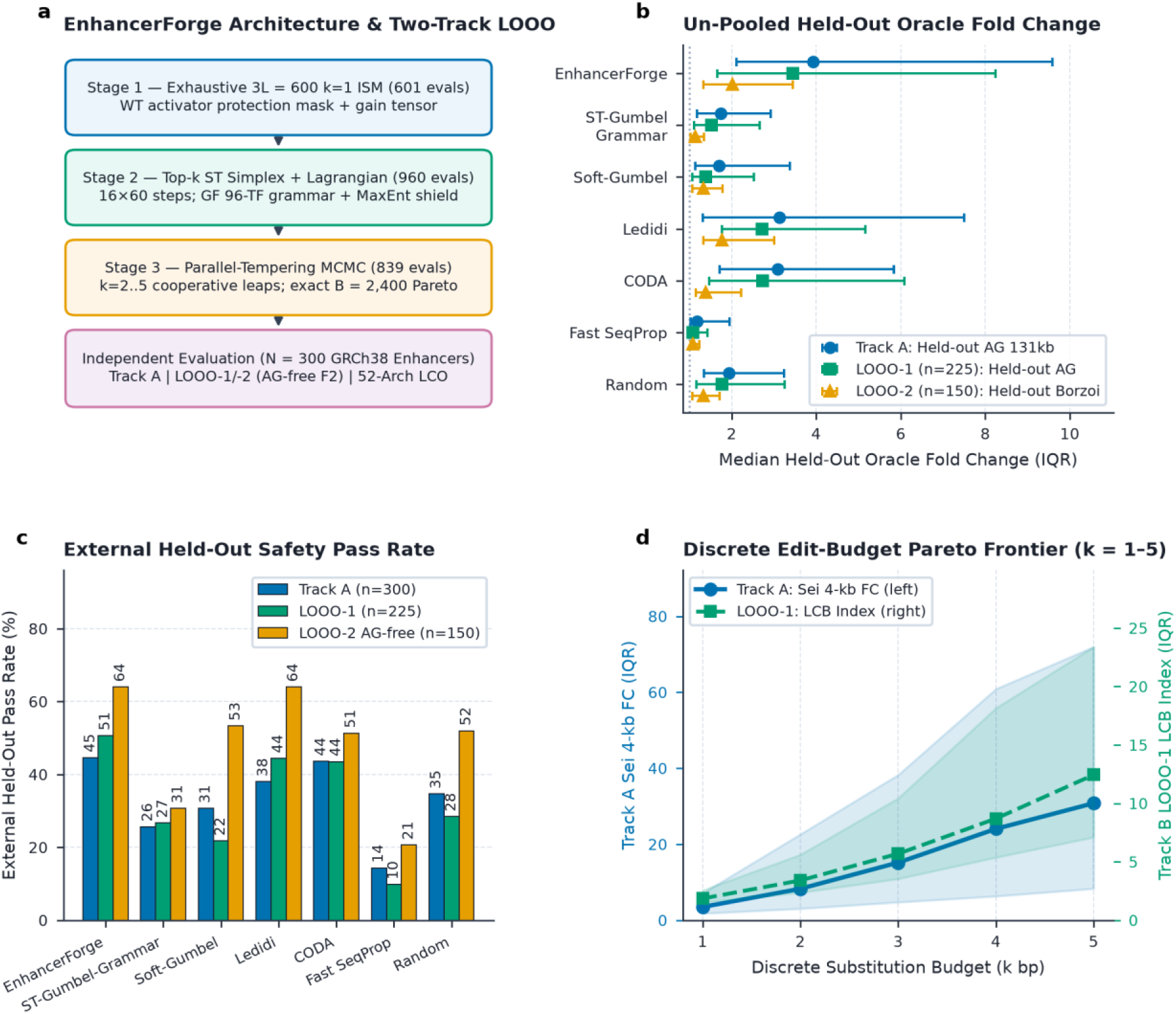
Three-stage EnhancerForge architecture and un-pooled two-track leave-one-oracle-out (LOOO) benchmark across 300 GRCh38 enhancers (*k* ≤ 5 edits; evaluation budget *B* = 2,400 in Track A and LOOO-1, *B* = 600 in LOOO-2). (a) Schematic of EnhancerForge (1 + 600 + 960 + 839 = 2,400 exact queries) and multi-oracle evaluation. (b) Median held-out oracle fold change (with interquartile range [IQR] error bars) across all seven methods on Track A (held-out AlphaGenome 131-kb), LOOO-1 (*n* = 225, held-out AlphaGenome 131-kb), and LOOO-2 (*n* = 150, held-out Borzoi 524-kb). (c) External held-out safety pass rate (%, zero baseline): pan-lineage external safety on Track A (45%) and LOOO-1 (51%), and AlphaGenome– and MaxEnt-free external pass on LOOO-2 (64% EnhancerForge, tied with ungated Ledidi 64%, vs. 21%–53% across remaining baselines). (d) Discrete edit-budget Pareto frontier (*k* = 1–5 bp, median guiding fold change with IQR shading) for EnhancerForge on Track A (3.50× to 30.80×) and LOOO-1 (1.86× to 12.44×).

### 2.3 Paralog-exempt grammar and non-circular conservation

Our grammar engine scans 96 JASPAR 2024 position weight matrices (PWMs) [35] at MOODS-style exact *P* = 10⁻⁴ cutoffs [36] for activator preservation, 10.5-bp helical phasing [2], repressor veto (REST, GFI1/GFI1B, ZBTB7A, SNAI1/2, ZEB1), ectopic CTCF veto, and paralog-exempt off-lineage veto (Grammar Fidelity, GF). Out-of-sample conservation was audited on 52 Vierstra archetype-disjoint clusters (Pearson correlation coefficient [PCC] < 0.50 to all in-loop PWMs) [37] and 400 held-out Sei ChIP tracks.

### 2.4 Two-tier splicing defense and gene-clustered conformal risk control

Tier 1 applies a fast MaxEntScan-inspired 9-mer donor and 23-mer acceptor filter [25] on transcribed strands with alignment-aware insertion scoring. Tier 2 calibrates bidirectional 1-bp AlphaGenome probabilities via Gene-Clustered Split CRC (Supplementary Note S2) [38, 39]. We unified 32,304 deduplicated variants across 1,719 GENCODE v46 HGNC genes—27,733 MFASS minigene variants [22] (2,185 Ensembl exon IDs mapped to 1,595 HGNC genes), 3,893 *BRCA1* saturation genome editing (SGE) variants [23], 76 Hanna base-editing hits [24] (*BRCA1*/*BRCA2* exon distances 1–35 bp, median 3 bp), and 634 Ensembl-VEP-verified ClinVar deep-intronic variants (32 duplicates removed). Splitting strictly by HGNC gene (860 calibration vs. 859 test genes; zero overlap) defines bounded per-gene loss *L*_g_(τ) ∈ [0, 1]; choosing the largest τ̂ with (∑*L*_g_(τ) + 1)/(*G*_cal_ + 1) ≤ α (α = 0.01, cap 0.070) guarantees expected held-out gene-averaged risk ≤ α whenever *G*_cal_ ≥ 99, verified across 500 random splits and paired gene bootstraps (*B* = 2,000, Phipson–Smyth *P*-values [40]).

### 2.5 Clinical atlas, therapeutic index, CRISPR biophysics, and patient haplotypes

Our 76-locus noncoding clinical atlas has zero GENCODE v46 Basic coding-sequence (CDS) overlap (42 Cohort I reactivation, 28 Cohort II attenuation, 6 intergenic endogenous-CTCF 3D boundaries across nine tumor–progenitor dyads and 18 monogenic loci). Cohort II separated 22 selective therapeutic-index loci (20 pan-cancer plus *BCL11A* +58/+55 erythroid) from 6 primary-tissue monogenic controls (*APOC3*, *PCSK9*, *ANGPTL3*, *LPA*, *TTR*, *SNCA*); sign-aware *L*_TI_ maximized tumor modulation while penalizing progenitor drift. Across six delivery regimes (456 designs), four base editors (ABE8e, ABE9-narrow, TadCBE, dual-BE; >100 bp opposite-strand D10A nick guard) audited ≥95% bystander allele mass via a parametric BE-Hive-inspired kernel [26], whereas prime editing (epegRNA PE3b) enforced zero TTTT terminators, Sugimoto PBS *T*_m_ ∈ [30, 46] °C [28], multi-hairpin Nussinov folding Δ*G* > −4.0 kcal/mol [27], and 15–100 bp opposite-strand nicking.

Boundary repair inserted a 17-bp CpG-free, GT-free CTCF motif (TGGCCAGCAGGGGGCAG / CTGCCCCCTGCTGGCCA) and compared normalized insulation (−Δlog₂[Cross/Within]) against an unmethylated canonical Hashimoto CTCF control [34] (TGGCCGCCAGGGGGCGC) and its insert-only CG → TG deaminated form. Across 30 noncoding haplotypes (15 PCAWG somatic drivers [30], 15 GWAS loci including 11q13 *CCND1* PRE2 rs75915166 [31]), strand-symmetric Doench 2016 240 × 16 Cutting Frequency Determination (CFD) matrices [32] scored allele-selective targeting [33] (<5% wild-type cleavage directly or with 1-nt synthetic-mismatch rescue).

### 2.6 Statistical inference, wet-lab cohorts, and software environment

Clustered continuous outcomes used random-intercept, random-slope linear mixed-effects models (MixedLM, cluster-*t* df) and paired cluster Wilcoxon tests. Stratified proportions used Cochran–Mantel–Haenszel (CMH) odds ratios with Woolf *Q*, Exchangeable generalized estimating equations (GEE) [41], and cluster Clopper–Pearson 97.5% upper bounds; equivalence used paired locus-clustered two one-sided tests (TOST) [42]; multiplicity controlled Benjamini–Hochberg false discovery rate (FDR, *q*) [43] and two-stage Benjamini–Bogomolov tree FDR [44]. Seven public wet-lab datasets (161,936 distinct measurements; 162,661 pillar-level evaluations) were staged from primary repositories [7, 14, 22–24, 45–50] on strict held-out chromosomes (chr7/13 Malinois, chr8/9 Sei). EnhancerForge (Python ≥3.10, MIT License; archived at https://doi.org/10.5281/zenodo.24972707) separates lightweight CPU verification from optional PyTorch/GPU inference (NVIDIA H100), enabling offline laptop verification via pytest –q and verify_reproducibility.py.

## 3. Results

### 3.1 Three-stage hybrid optimization leads potency, megabase transfer, and clinical pass rate

On Track A (*N* = 300; Table 1, Fig. 1b–d, Supplementary Table S1), EnhancerForge overcame the potency–safety trade-off of single-stage constrained search (ST-Gumbel-Grammar), leading simultaneously in guiding activation, held-out megabase transfer, grammar fidelity, and strict clinical pass rate. It achieved 30.80× median Sei fold change versus 21.65× CODA (Wilcoxon *q* = 9.65 × 10⁻³⁷), 20.68× Ledidi (*q* = 1.84 × 10⁻²⁶), and 2.01×–8.70× across the remaining four baselines, rising monotonically across *k* = 1–5 edits (3.50× to 30.80×; Fig. 1d). These edits generalized strongly to untouched megabase models—3.92× median AlphaGenome 131-kb DNase (Spearman ρ = 0.451, *P* = 1.92 × 10⁻¹⁶) and 1.58× Borzoi 524-kb primary activity across all four lineages and held-out chromosomes (Supplementary Fig. S1)—while abolishing ectopic motif creation (0.0% vs. 26.0%– 47.7% in unconstrained comparators; Supplementary Fig. S2a–b). Consequently, strict clinical pass rate nearly doubled every comparator (44.67% vs. 10.00%–25.67%; *q* ≤ 1.75 × 10⁻⁸), while also leading purely external pan-lineage safety (44.67% vs. 43.67% CODA, 38.00% Ledidi).

**Table 1.** Matched-budget multi-oracle benchmark across Track A (*N* = 300) and un-pooled Track B (LOOO-1, *n* = 225; LOOO-2, *n* = 150).

| **Track / Fold** | **Method** | **Guiding FC\*** | **Malinois Δlog<sub>2</sub>** | **AG 131-kb FC†** | **Borzoi 524-kb FC** | **Mean GF** | **Vierstra Ret. (%)** | **Ectopic Viol. (%)** | **Splice ≥ τ̂ (%)** | **Ext. Pass (%)‡** | **Strict Pass (%)** |
|---|---|---|---|---|---|---|---|---|---|---|---|
| **Track A** (*N* = 300, Sei) | **EnhancerForge** | **30.80×** | **+1.014** | **3.92×** | **1.58×** | **0.991** | **96.4%** | **0.0%** | 16.0% | **44.7%** | **44.7%** |
| Track A (*N* = 300) | CODA | 21.65× | +0.818 | 3.09× | 1.50× | 0.824 | 93.7% | 45.3% | 12.3% | 43.7% | 23.0% |
| Track A (*N* = 300) | Ledidi | 20.68× | +0.797 | 3.13× | 1.39× | 0.828 | 95.5% | 47.7% | 11.0% | 38.0% | 17.3% |
| Track A (*N* = 300) | Random | 8.70× | +0.418 | 1.93× | 1.30× | 0.842 | 96.3% | 41.3% | 11.3% | 34.7% | 19.7% |
| Track A (*N* = 300) | ST-Gumbel-Grammar | 6.11× | +0.287 | 1.74× | 1.18× | 0.975 | 95.0% | 0.0% | 9.7% | 25.7% | 25.7% |
| Track A (*N* = 300) | Soft-Gumbel | 4.72× | +0.297 | 1.71× | 1.17× | 0.898 | 95.8% | 30.0% | 9.7% | 30.7% | 20.0% |
| Track A (*N* = 300) | FastSeqProp | 2.01× | +0.136 | 1.18× | 1.06× | 0.896 | 96.2% | 26.0% | 6.3% | 14.3% | 10.0% |
| **LOOO-1** (*n* = 225, Sei+Mal) | **EnhancerForge** | **12.44×** | **+4.123** | **3.44×** | **1.78×** | **0.991** | 93.6% | **0.0%** | 16.9% | **50.7%** | **50.7%** |
| LOOO-1 (*n* = 225) | Ledidi | 8.97× | +3.023 | 2.72× | 1.53× | 0.829 | 92.6% | 53.3% | 17.3% | 44.4% | 22.7% |
| LOOO-1 (*n* = 225) | CODA | 8.32× | +3.068 | 2.73× | 1.60× | 0.804 | 93.1% | 57.8% | 17.3% | 43.6% | 18.7% |
| LOOO-1 (*n* = 225) | Random | 3.73× | +1.715 | 1.77× | 1.23× | 0.851 | 97.3% | 44.4% | 12.0% | 28.4% | 15.6% |
| LOOO-1 (*n* = 225) | ST-Gumbel-Grammar | 2.52× | +1.260 | 1.53× | 1.18× | 0.972 | 95.9% | 0.0% | 8.9% | 26.7% | 26.7% |
| **LOOO-2** (*n* = 150, Sei+AG16k) | **EnhancerForge** | **7.99×** | **+0.977** | **4.62×**† | **2.02×** | **0.990** | 95.1% | **0.0%** | 22.0% | **64.0%**‡ | **48.0%** |
| LOOO-2 (*n* = 150) | Ledidi | 7.97× | +0.964 | 4.26×† | 1.76× | 0.848 | 97.7% | 40.7% | 22.7% | **64.0%**‡ | 31.3% |
| LOOO-2 (*n* = 150) | CODA | 4.51× | +0.656 | 3.16×† | 1.39× | 0.850 | 94.2% | 40.0% | 18.7% | 51.3%‡ | 26.7% |
| LOOO-2 (*n* = 150) | Random | 3.39× | +0.428 | 2.28×† | 1.33× | 0.876 | 96.0% | 36.0% | 14.7% | 52.0%‡ | 23.3% |
| LOOO-2 (*n* = 150) | ST-Gumbel-Grammar | 1.97× | +0.180 | 1.72×† | 1.14× | 0.970 | 95.0% | 0.0% | 10.7% | 30.7%‡ | 23.3% |

\**FC, fold change; AG, AlphaGenome; Ret., retention; Viol., violation; Ext., external. Guiding FC reports median Sei 4-kb fold change in Track A and median standardized LCB composite fold change in Track B (raw Sei target FC = 16.81× in LOOO-1 and 16.27× in LOOO-2 for EnhancerForge; all seven comparators in Supplementary Table S1). †AlphaGenome 131-kb DNase is held out in Track A and LOOO-1; AlphaGenome 16-kb was in-loop in LOOO-2. ‡Ext. Pass reports pan-lineage external safety in Track A and LOOO-1, and the AlphaGenome- and MaxEnt-free external criterion in LOOO-2 (grammar- and Tier-1 splice-gated LOOO-2 pass = 64.0% EnhancerForge vs. 20.0% Ledidi).*

In un-pooled Track B benchmarks (Table 1, Fig. 1b–c), EnhancerForge led LOOO-Fold 1 (*n* = 225) on untouched AlphaGenome 131-kb (3.44×), untouched Borzoi 524-kb (1.78×; *q* ≤ 1.23 × 10⁻⁵ vs. CODA and Ledidi), external safety (50.67% vs. 44.44% Ledidi, *q* = 0.0832; 43.56% CODA, *q* = 0.0306), and strict clinical pass (50.67% vs. 7.56%–26.67%). In LOOO-Fold 2 (*n* = 150, *B* = 600), EnhancerForge (64.00%) tied ungated Ledidi (64.00%, McNemar *P* = 1.000) on the strictly AlphaGenome– and MaxEnt-free external criterion while surpassing all five remaining baselines (20.67%–53.33%; *q* ≤ 0.0276). Meanwhile, EnhancerForge beat Ledidi on continuous untouched Borzoi 524-kb gain (2.02× vs. 1.76×, *q* = 0.0206) and decisively outperformed every comparator once motif grammar and splicing compliance were required (64.00% vs. 20.00% Ledidi on grammar– and Tier-1 splice-gated held-out pass, *q* = 1.16 × 10⁻¹⁴; 48.00% vs. 31.33% on strict clinical pass).

### 3.2 Non-circular conservation and cumulative ablation explain potency-neutral hard gating

Auditing all 300 Track A designs against 52 Vierstra archetype-disjoint clusters and 400 held-out neural ChIP tracks confirmed that biophysical regularization avoided motif circularity (Fig. 2a–b, Supplementary Fig. S2c–d). Even with 1.4–3.5-fold stronger activation, EnhancerForge preserved 96.4% of wild-type disjoint archetypes (exceeding CODA 93.7% and Ledidi 95.5%), recorded 0.0% Polycomb/REST ChIP ceiling violations, and kept AlphaGenome CTCF/H3K27me3 surges to 1.0% (vs. 1.3%–4.0% in Ledidi/CODA/Random); modest local Sei CTCF elevations (9.0% vs. 6.3% Ledidi) accompanied chromatin opening and were filtered post-hoc.

**Fig. 2.**
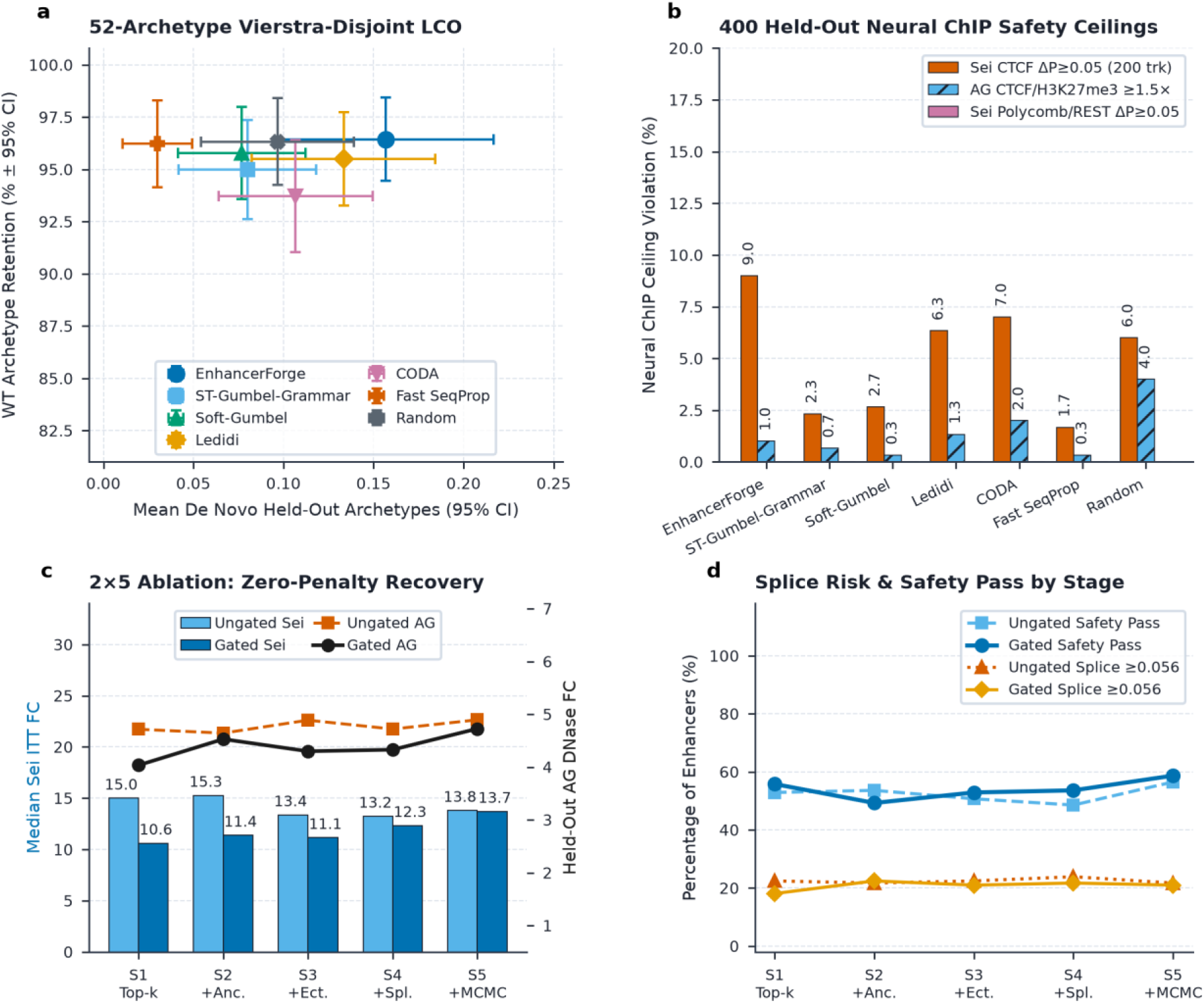
Non-circular motif conservation, 400-track neural ChIP safety ceilings, and cumulative 2 × 5 factorial ablation. (a) Wild-type retention (% ± 95% confidence interval [CI]) versus de novo hit rate on 52 Vierstra archetype-disjoint transcription-factor (TF) clusters (Pearson correlation < 0.50, Track A *N* = 300). (b) Violation rates (%) across pre-specified neural ChIP ceilings (Sei 200-track CTCF Δ*P* ≥ 0.05, AlphaGenome CTCF/H3K27me3 ≥ 1.5×, and Sei 200-track Polycomb/REST Δ*P* ≥ 0.05 [0.0% across all methods]). (c) Cumulative 2 × 5 factorial ablation (*N* = 138): paired ungated versus hard-gated median Sei intention-to-treat (ITT) fold change (bars) and held-out AlphaGenome 131-kb DNase fold change (lines), demonstrating potency-neutral convergence at Configuration S5 (13.80× vs. 13.70×, *P*_TOST_ = 6.91 × 10⁻⁴⁴). (d) External safety pass rate (%) and Tier-2 conformal splice risk (Δ*P* ≥ 0.0558) across Configurations S1–S5.

A cumulative 2 × 5 factorial ablation across 138 reference enhancers explained why hard gating becomes potency-neutral (Table 2, Fig. 2c–d, Supplementary Table S2). Hard-gating unconstrained straight-through search (Configuration S1) inflicted a 29.3% Sei potency loss (14.99× to 10.60×), which narrowed across Configurations S2–S4 and vanished once Stage 3 pre-screened parallel-tempering MCMC was activated (Configuration S5: 13.70× hard-gated vs. 13.80× ungated, 58.7% vs. 56.5% external pass; paired TOST within ±0.10 log₂: Δ = +0.0149 log₂ [ungated − gated], 90% CI [+0.0080, +0.0218], *P*_TOST_ = 6.91 × 10⁻⁴⁴; Wilcoxon TOST *P* = 2.99 × 10⁻²¹). Crucially, even with in-loop 9-mer/23-mer splice filtering active, 16%–22% of aggressive edits still exceeded our megabase AlphaGenome splice cutoff via distal exon-definition interactions >25 bp away, highlighting why fast local filters require certified megabase screening.

**Table 2.** Cumulative 2 × 5 factorial ablation across 138 reference enhancers.

| **Cumulative Configuration** | **Ungated Sei ITT FC** | **Hard-Gated Sei ITT FC** | **Gating Retention (%)** | **Ungated AG DNase FC** | **Hard-Gated AG DNase FC** | **Gated Splice ≥ τ̂ (%)** | **Hard-Gated Ext. Pass (%)** |
|---|---|---|---|---|---|---|---|
| S1: Unconstrained Top-*k* ST | 14.99× | 10.60× | 70.7% | 4.72× | 4.03× | 18.1% | 55.8% |
| S2: + GF Anchor Preservation | 15.27× | 11.38× | 74.5% | 4.64× | 4.53× | 22.5% | 49.3% |
| S3: + Ectopic Veto & Helical Phase | 13.36× | 11.14× | 83.4% | 4.89× | 4.30× | 21.0% | 52.9% |
| S4: + Local Splicing Shield | 13.23× | 12.32× | 93.1% | 4.72× | 4.33× | 21.7% | 53.6% |
| **S5: + Stage 3 Memetic MCMC (Full)** | **13.80×** | **13.70×** | **99.3% (*P*<sub>TOST</sub> = 6.91 × 10<sup>−44</sup>)** | **4.90×** | **4.73×** | **21.0%** | **58.7%** |

### 3.3 Gene-clustered conformal risk control certifies splicing safety across 1,719 genes

On the 859 untouched test genes (*n* = 18,529 variants, 886 splice-disrupting; Supplementary Table S7), construct-aware AlphaGenome 1-bp achieved area under the receiver operating characteristic curve (AUROC) = 0.9096 and precision–recall area under the curve (PR-AUC) = 0.6070 (Platt expected calibration error [ECE] = 0.0077; Fig. 3a–b). Under gene-clustered paired bootstrapping (*B* = 2,000), it strongly outperformed our local MaxEntScan-inspired shield (AUROC 0.7614, PR-AUC 0.2984; ΔAUROC = +0.1482, 95% CI [+0.1333, +0.1695], exact *P* = 1.00 × 10⁻³, *q* = 1.47 × 10⁻³, Wald *P* = 1.14 × 10⁻⁶²), native GRCh38-only AlphaGenome lacking the cloned MFASS minigene context (AUROC 0.8699, PR-AUC 0.5336; ΔAUROC = +0.0397, *P* = 1.00 × 10⁻³, ΔPR-AUC = +0.0735, Wald *P* = 0.0129), and a 4-kb chromatin control (Sei, AUROC 0.5653; ΔAUROC = +0.3442, *P* = 1.00 × 10⁻³; Supplementary Fig. S3a–b).

**Fig. 3.**
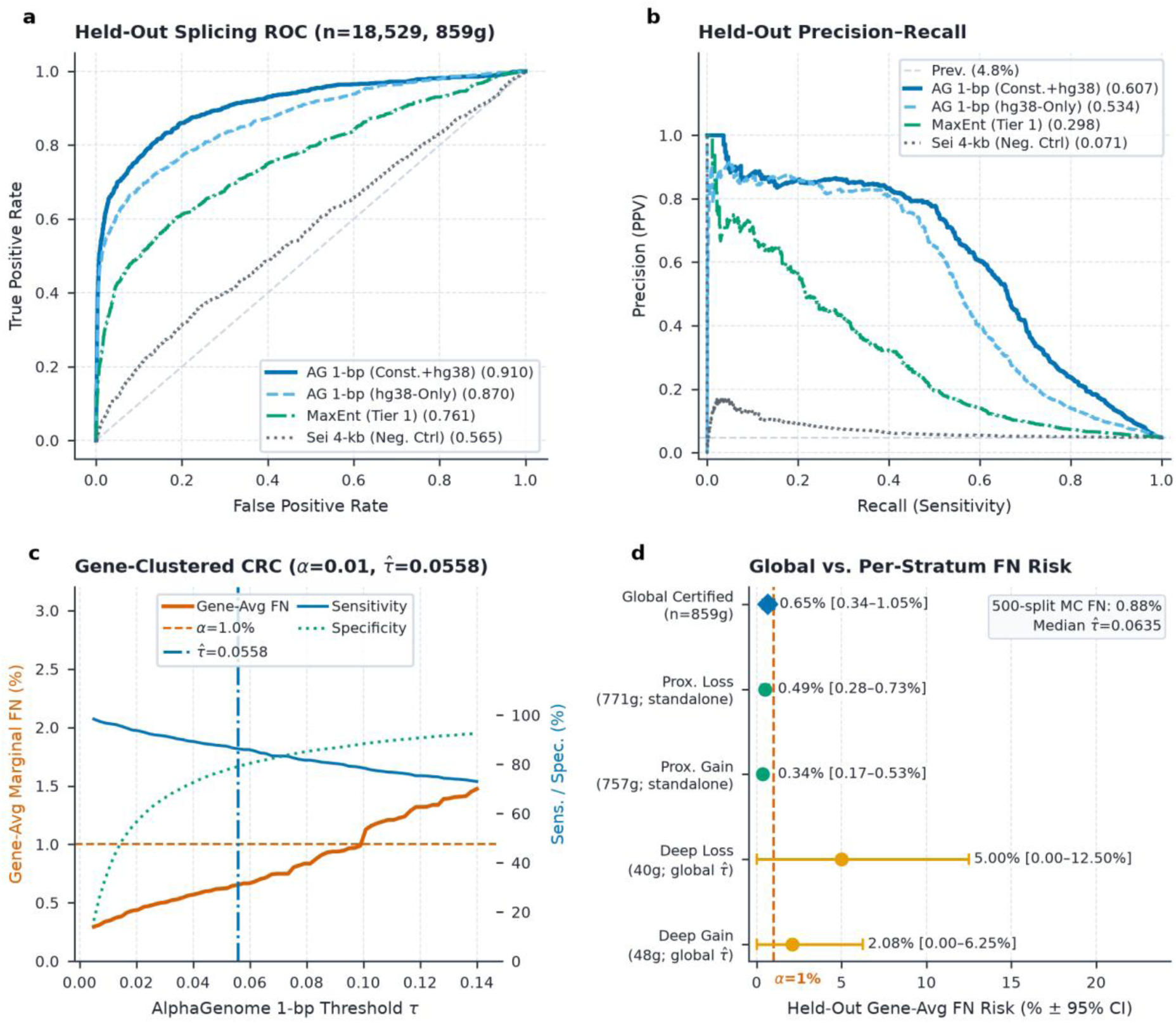
Two-tier splicing defense and exact Gene-Clustered Split Conformal Risk Control (CRC; α = 0.01, 32,304 unique variants across 1,719 HGNC genes). (a) Held-out receiver operating characteristic (ROC) curves (*n* = 18,529, 859 untouched genes) comparing construct-aware AlphaGenome 1-bp (AUROC 0.910), native hg38-only AlphaGenome (0.870), MaxEntSpliceShield (0.761), and Sei 4-kb negative control (0.565). (b) Precision–recall curves (average precision [AP] = 0.607 vs. 0.534, 0.298, and 0.071; baseline prevalence 4.8%). (c) Gene-averaged marginal false-negative (FN) risk, sensitivity, and specificity versus threshold τ, highlighting certified τ̂ = 0.0558 (0.654% FN, 86.3% sensitivity, 79.2% specificity). (d) Global certified versus per-stratum diagnostic held-out gene-averaged FN risk (95% gene-clustered bootstrap CIs), distinguishing standalone feasible proximal strata (0.49%, 0.34%) from underpowered deep-intronic strata (*G*_cal_ = 36 < 99) inheriting τ̂, alongside 500-split Monte Carlo verification (mean gene FN = 0.88%, median τ̂ = 0.0635).

Exact gene-clustered split CRC at α = 0.01 certified τ̂ = 0.05585 (calibration bound 0.00990 ≤ 0.01; operational cap 0.070 inactive globally; Fig. 3c–d), delivering 0.654% held-out gene-averaged false-negative risk (95% CI [0.344%, 1.051%]), 0.653% variant-level risk ([0.363%, 0.897%]), 86.34% sensitivity, and 79.15% specificity. Across 500 random 50/50 gene splits, mean held-out gene-averaged risk was 0.875% ≤ 1.00% (median τ̂ = 0.0635, IQR 0.0566–0.0687). Junction-proximal loss (778 calibration genes; 0.49% risk) and proximal gain (769 genes; 0.34%, capped at 0.070) comfortably exceed the 99-gene standalone feasibility floor, whereas deep-intronic loss and gain currently contain only 36 calibration genes each (5 and 13 calibration positives; held-out risk 5.00% [0.00%–12.50%] and 2.08% [0.00%–6.25%], missing four variants in *CFTR*, *CDH11*, *NMNAT2*, and *SLC6A9*; Fig. 3d, Supplementary Fig. S3c–d). Rather than pooling positives across strata—which breaks per-stratum exchangeability—EnhancerForge flags sparse deep-intronic strata as underpowered for standalone 1% bounds and enforces τ̂ = 0.05585.

### 3.4 Prime editing, progenitor sparing, and 3D boundary rescue across 76 clinical loci

Separating safety-only certification from **joint efficacy-and-safety** across all 456 clinical designs exposed a stark delivery bottleneck for base editors (Table 3, Fig. 4a, Supplementary Tables S3–S4). While 385 designs (84.43%, 72 loci) met full safety standards with zero conformal splicing failures (97.5% cluster Clopper–Pearson upper bound 4.99%; unclustered 0.95%) and zero bystander ectopic violations, requiring directional target efficacy (AlphaGenome DNase ≥1.25× potentiation, ≤0.80× attenuation, or CTCF ChIP ≥1.50× rescue) reduced base-editor success to 10.53%–15.79%. In contrast, epegRNA PE3b achieved 43.42% (33/76 loci, 89.2% of unconstrained 48.68%)—a 2.7–4.1-fold advantage—yielding valid, TTTT-free guides at 75 of 76 loci (median PBS *T*_m_ 38.08 °C, Δ*G* −3.00 kcal/mol; Supplementary Fig. S4) with only the 78.0%-GC *TERT* promoter folding-refractory. Across Cohort I reactivation (42/42 transcription start sites [TSSs] co-enclosed), epegRNAs drove 1.62× median Sei and 1.27× AlphaGenome DNase gains (38.1% exceeding 1.15× distal exonic RNA-seq).

**Fig. 4.**
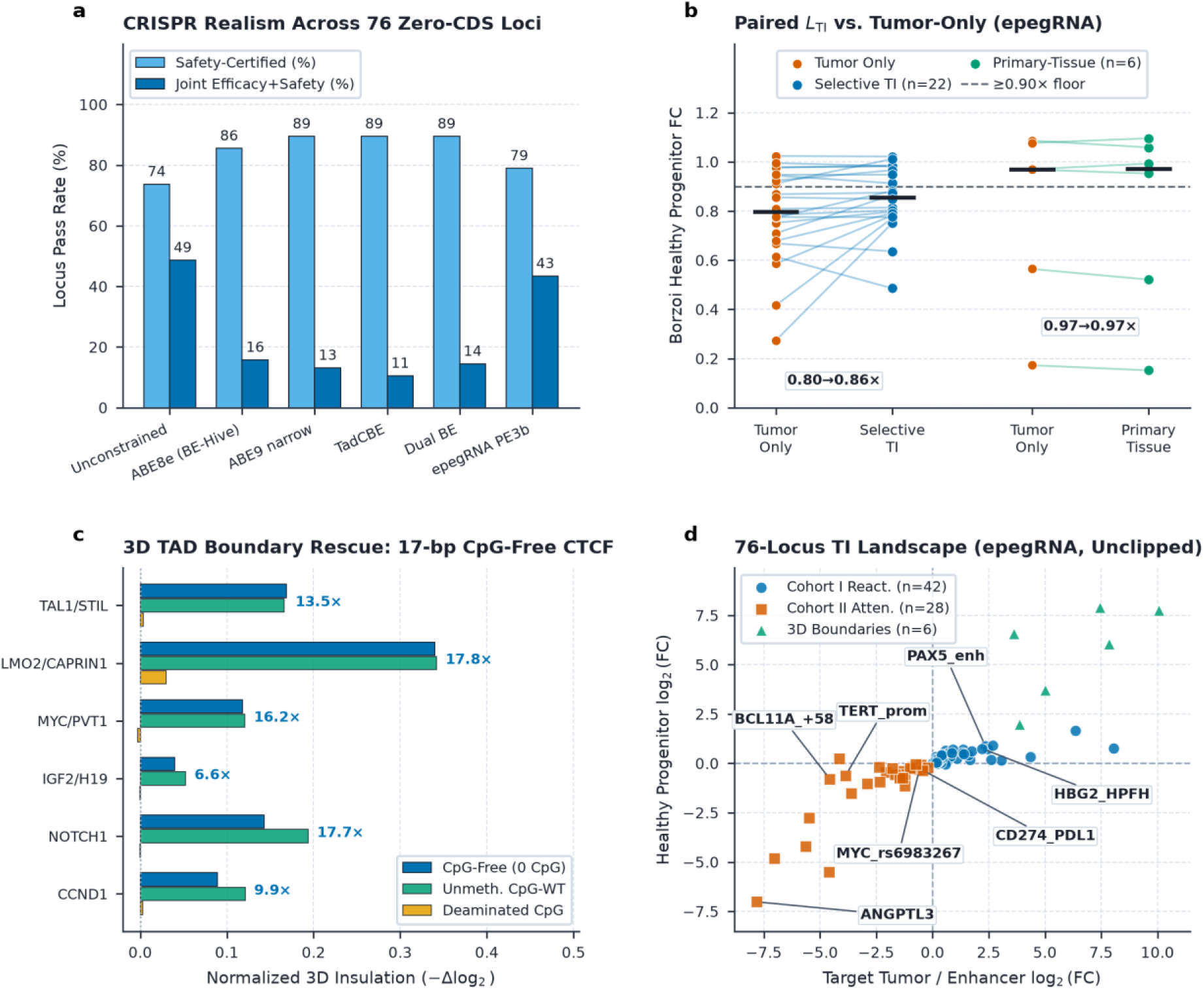
CRISPR delivery realism, paired therapeutic-index progenitor sparing, and 3D topologically associating domain (TAD) boundary restoration across 76 noncoding clinical loci (456 designs). (a) Safety-only versus joint efficacy-and-safety pass rate (%, zero baseline) across six CRISPR modalities (epegRNA PE3b 43% vs. base editors 11%–16%). (b) Paired Borzoi 524-kb healthy progenitor retention (epegRNA PE3b) comparing tumor-only versus sign-aware *L*_TI_ design on the 22 selective-TI attenuation loci (0.80× to 0.86×, MixedLM *t*-*P* = 0.036, paired Wilcoxon *P* = 0.033; pooled random-slope 0.78× to 0.85×, two-cohort BH *q* = 0.049) versus the 6 primary-tissue monogenic specificity controls (0.97× to 0.97×, epegRNA *t*-*P* = 0.356; pooled 0.95× to 0.94×, *q* = 0.929). (c) Normalized 3D insulation restoration (−Δlog₂[Cross/Within]) and CTCF ChIP gain across all 6 intergenic endogenous-CTCF boundaries comparing the 17-bp CpG-free, GT-free insert (14.87× median CTCF, +0.1305 median insulation) against both the unmethylated canonical CpG-WT Hashimoto CTCF control (+0.1437) and its localized insert-only CpG-deaminated counterpart (+0.0014 median; 100.0× CpG-WT collapse, 90.8× CpG-free advantage). (d) Unclipped 76-locus therapeutic-index landscape (epegRNA PE3b) plotting target chromatin log₂(FC) versus healthy progenitor log₂(FC) with non-overlapping exemplar callouts (*TERT* promoter, *MYC* rs6983267, *BCL11A* +58, *HBG2* HPFH, *PAX5* enhancer, *CD274*/*PDL1*, and *ANGPTL3*).

**Table 3.**
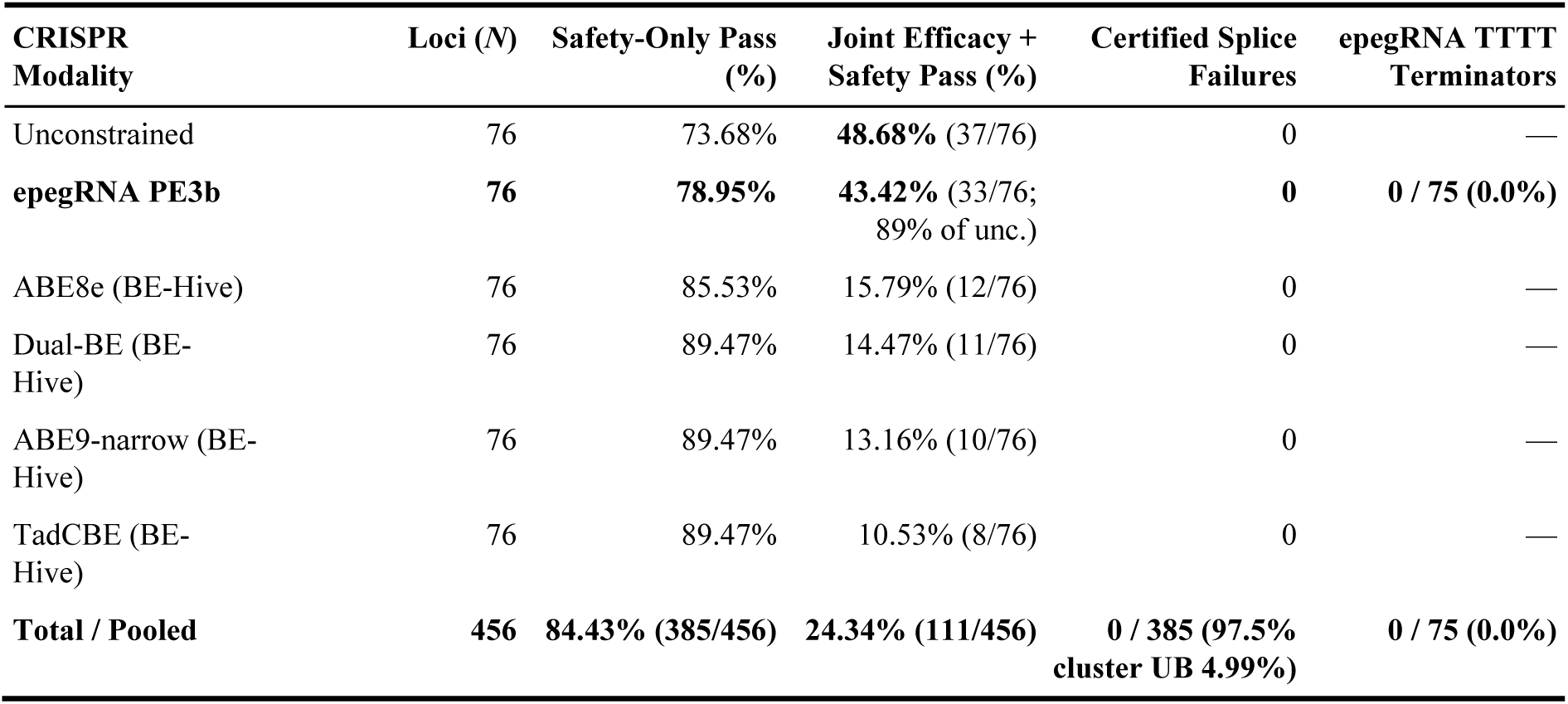
Six-modality CRISPR delivery realism across 76 noncoding clinical loci (456 designs).

Across Cohort II attenuation (Fig. 4b, d), paired *L*_TI_ design significantly improved untouched Borzoi 524-kb healthy progenitor retention on the 22 selective-TI loci under random-slope MixedLM (pooled median 0.776× to 0.854×, β = +0.0743, cluster *t*-*P* = 0.0243, two-cohort BH *q* = 0.0486, Wilcoxon *P* = 0.0462), consistent across epegRNA PE3b alone (0.797× to 0.857×, *t*-*P* = 0.0357, Wilcoxon *P* = 0.0333, nested *q* = 0.0536) and the 20 pan-cancer loci (0.766× to 0.870×, *t*-*P* = 0.0300, nested *q* = 0.0536). Conversely, the 6 primary-tissue monogenic controls behaved as a null specificity check (pooled 0.951× to 0.940×, *t*-*P* = 0.929, *q* = 0.929; tumor-potency TOST *P* = 0.0124). On the 22 selective-TI loci, tumor-potency equivalence testing (±0.15 log₂) was inconclusive (*P* = 0.230–0.310), reflecting locus-specific potency–sparing trade-offs at shared super-enhancers.

Across all six intergenic 3D boundaries (*TAL1*/*STIL*, *LMO2*/*CAPRIN1*, *MYC*/*PVT1*, *IGF2*/*H19*, *NOTCH1*, *CCND1*; Fig. 4c), inserting our 17-bp CpG-free, GT-free CTCF motif (6/6 splice-safe, 0/6 TTTT, PBS *T*_m_ 35.30–39.00 °C) drove 14.87× median CTCF ChIP gain and restored +0.1305 median normalized 3D insulation (+0.0396 *IGF2*/*H19* to +0.3397 *LMO2*/*CAPRIN1*; *CCND1* +0.0890).

Although an unmethylated canonical CpG-bearing Hashimoto control insulated comparably (+0.1437 median), insert-only CG → TG deamination collapsed it 100.0-fold to +0.0014, conferring a 90.8-fold durability advantage on our CpG-free insert. Five of six boundaries (83.3%) passed full certification, while GC-rich *IGF2*/*H19* exceeded the multi-hairpin folding ceiling (Δ*G* = −8.9 kcal/mol).

### 3.5 Empirical validation across 161,936 wet-lab measurements and 30 patient haplotypes

Independent validation across seven human wet-lab cohorts (161,936 distinct measurements; Table 4, Figs. 5–6, Supplementary Figs. S5–S6, Supplementary Tables S5–S8b) corroborated every design principle. Across 93,435 Gosai OL46 synthetic enhancers [14], repressor controls (*n* = 11,897) were 90.59% inactive. Among 81,538 activator-seeking designs, grammar-clean elements (3.85%) passed strict selectivity significantly more often than violating elements under CMH (OR = 1.338, *q* = 4.73 × 10⁻¹⁰; 13/17 strata positive) and Exchangeable GEE (74.74% vs. 62.07%, OR = 1.272, *q* = 9.57 × 10⁻⁴), alongside significant inter-algorithm heterogeneity (Woolf *Q* = 36.88, *P* = 1.21 × 10⁻⁴; Fig. 5a). Under random-slope MixedLM, CpG-island mimicry (>6% CpG) significantly eroded specificity (β = −0.207 log₂, *t*-*P* = 0.0224, *q* = 0.0295, Benjamini–Bogomolov *q* = 0.0412), whereas ectopic CTCF (β = −0.168, *t*-*P* = 0.141) and GFI1/GFI1B (β = −0.141, *t*-*P* = 0.148) trended negatively and continuous

**Fig. 5.**
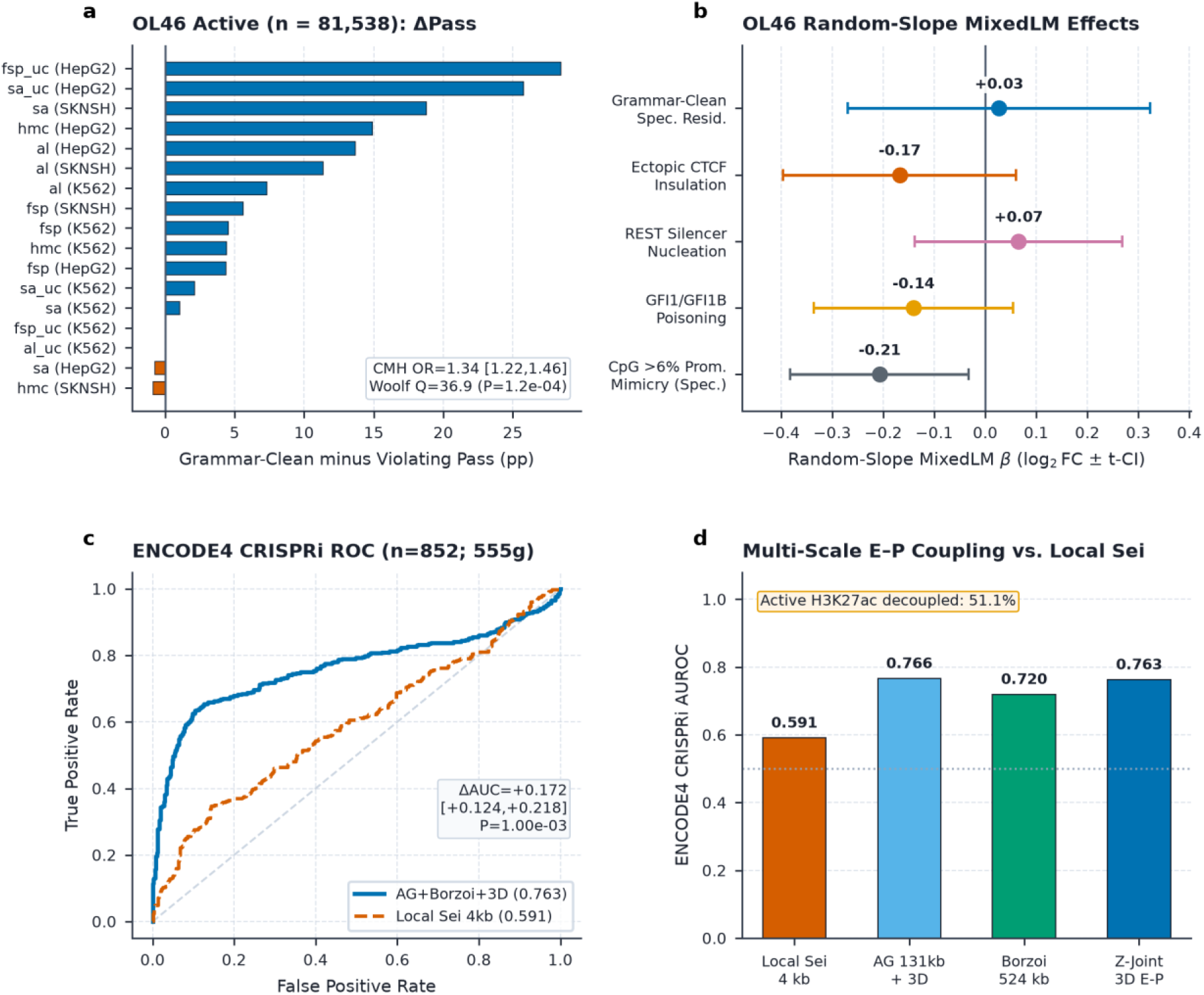
Independent wet-lab validation on Gosai OL46 (93,435 synthetic enhancers) and ENCODE4 K562 CRISPRi (*n* = 852 pairs, 555 genes). (a) Per-stratum grammar-clean minus violating strict pass difference (percentage points) across all 17 active algorithm × cell-type strata (13/17 positive; Cochran–Mantel–Haenszel [CMH] OR = 1.34 [1.22, 1.46], Woolf *Q* = 36.9, *P* = 1.2 × 10⁻⁴). (b) Random-slope MixedLM wet-lab effect sizes (log₂FC ± cluster-*t* 95% CI) for grammar-clean specificity residual (+0.03, null), ectopic CTCF (−0.17), episomal REST (+0.07, null), GFI1/GFI1B (−0.14), and CpG >6% promoter mimicry (−0.21, *t*-*P* = 0.0224, *q* = 0.0295). (c) ENCODE4 K562 CRISPRi ROC curves comparing Z-joint AlphaGenome 131-kb + Borzoi 524-kb + 3D (AUROC 0.763) versus local Sei 4-kb (0.591; ΔAUROC = +0.172 [+0.124, +0.218], exact *P* = 1.00 × 10⁻³, *q* = 1.47 × 10⁻³). (d) Model-wise ENCODE4 CRISPRi AUROC highlighting 51.1% distal decoupling of active H3K27ac/DHS enhancers.

**Fig. 6.**
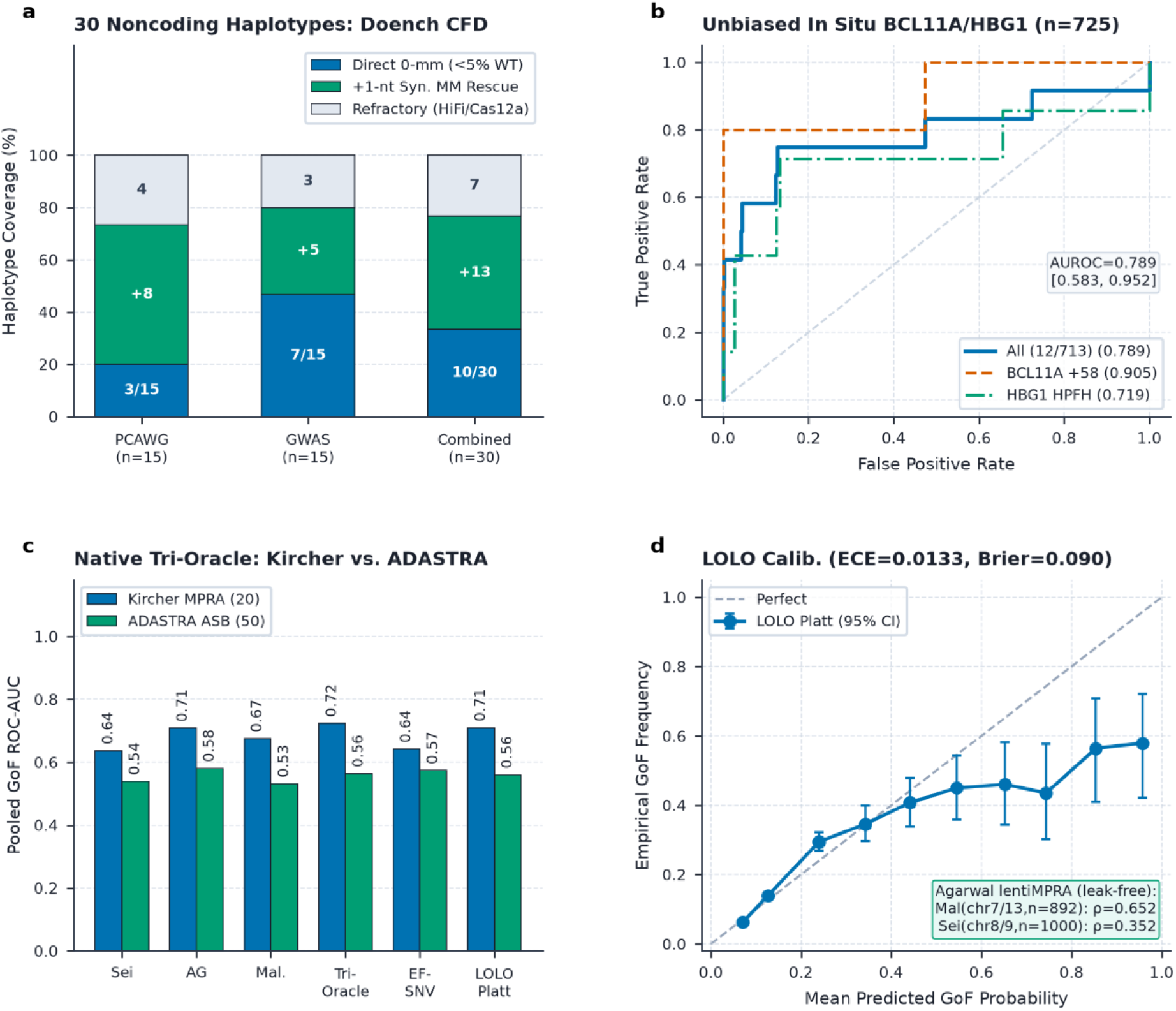
Phased noncoding haplotype allele selectivity, in situ *BCL11A*/*HBG1* editing, modality-stratified multi-oracle benchmarks, and leave-one-locus-out (LOLO) calibration. (a) Strand-symmetric Doench 2016 240 × 16 Cutting Frequency Determination (CFD) coverage across 30 noncoding haplotypes (15 PCAWG somatic, 15 GWAS germline): 10/30 direct 0-mismatch <5% wild-type CFD, 23/30 (76.7%) with 1-nt synthetic-mismatch rescue, and 7/30 refractory (HiFi-Cas9/Cas12a). (b) Unbiased in situ *BCL11A* +58 / *HBG1* HPFH ROC curves (*n* = 725: 12 causal vs. 713 flanking neutral single-nucleotide variants [SNVs]; AUROC = 0.789 [0.583, 0.952]). (c) Modality-stratified pooled gain-of-function (GoF) AUROC comparing single oracles, unconstrained tri-oracle, EF-SNV, and LOLO Platt separately on Kircher MPRA (20 loci) and balanced ADASTRA ChIP-seq allele-specific binding (ASB; 50 loci). (d) Ten-bin LOLO Platt reliability diagram (expected calibration error [ECE] = 0.0133, Brier = 0.090, Wilson 95% CIs) with inset summarizing held-out zero-shot correlations on Agarwal *Nature* 2025 K562 lentiMPRA (Malinois chr7/13, *n* = 892, ρ = 0.652; Sei chr8/9, *n* = 1,000, ρ = 0.352).

**Table 4.** Independent empirical validation across 161,936 distinct wet-lab measurements (162,661 pillar-level evaluations).

| **Cohort** | **Unit (*N*)** | **Primary Endpoint** | **Empirical Result** | **Significance** |
|---|---|---|---|---|
| **A.** Gosai OL46 Synthetic lentiMPRA | 93,435 elements | Grammar-clean pass, MixedLM & Sei ChIP | CMH OR = 1.338 (13/17 +, Woolf *Q* = 36.88); GEE 74.7% vs. 62.1% (OR = 1.272); CpG β = −0.207; Resid. β = +0.027 (null); Sei CTCF 2.23×, REST 1.11× | CMH *q* = 4.73 × 10<sup>−10</sup>; GEE *q* = 9.57 × 10<sup>−4</sup>; CpG *q* = 0.0295 (Wilc. *P* = 0.0094); Sei CTCF *P* < 10<sup>−300</sup>, REST *q* = 4.78 × 10<sup>−24</sup> |
| **B.** Splicing Benchmark (MFASS + *BRCA1* SGE + Hanna/ClinVar) | 32,304 variants (1,719 genes) | Gene-clustered split CRC (α = 0.01, τ̂ = 0.05585) | Held-out gene FN = 0.654% [0.344%–1.051%]; Sens. 86.34%; Spec. 79.15%; AUROC 0.9096; PR-AUC 0.6070; 500-split MC = 0.875% | Paired gene bootstrap vs. local shield ΔAUROC = +0.1482, *P* = 1.00 × 10<sup>−3</sup>, *q* = 1.47 × 10<sup>−3</sup> (Wald *P* = 1.14 × 10<sup>−62</sup>) |
| **C1.** ENCODE4 K562 CRISPRi E–P Pairs | 852 pairs (555 genes) | Z-joint AG + Borzoi + 3D vs. Sei 4-kb | AUROC 0.7629 (PR-AUC 0.7743) vs. Sei 0.5909 (51.1% active H3K27ac decoupled) | Gene-clustered ΔAUROC = +0.1719 [0.124, 0.218], *P* = 1.00 × 10<sup>−3</sup>, *q* = 1.47 × 10<sup>−3</sup> |
| **C2.** In Situ *BCL11A* +58 / *HBG1* HPFH\* | 725 variants (12 causal / 713 neutral) | Directional causal discrimination | AUROC = 0.7887 [0.583, 0.952] (*BCL11A* 0.905; *HBG1* 0.719) | Two-sided MW *P* = 5.98 × 10<sup>−4</sup>, *q* = 1.15 × 10<sup>−3</sup> |
| **C3a.** Kircher CAGI5 Saturation MPRA | 27,562 SNVs (20 loci) | EF-SNV & LOLO Platt vs. tri-oracle | EF-SNV 82.5% / Platt 84.0% Top-10 GoF (AUROC = 0.710); *SORT1* T-plasmid rescue (−1.19) | Paired TOST ±0.10: Δ = −0.0534, *P*<sub>TOST</sub> = 0.0214, *q* = 0.0295 (equivalent) |
| **C3b.** Balanced ADASTRA ChIP-seq ASB | 5,891 SNVs (50 loci: 25 K562 / 25 HepG2) | EF-SNV & LOLO Platt vs. tri-oracle | EF-SNV 60.4% Top-10 GoF; 70-locus ECE = 0.0133 (Brier = 0.0901, MCE = 0.378) | Paired TOST ±0.10: Δ = +0.0196, *P*<sub>TOST</sub> = 2.64 × 10<sup>−4</sup>, *q* = 6.00 × 10<sup>−4</sup> (equivalent) |
| **C4.** Held-Out Agarwal *Nature* 2025 lentiMPRA | 1,892 elements (chr7/13 & chr8/9) | Zero-shot correlation on held-out chromosomes | Malinois (chr7/13, *n* = 892) ρ = 0.6522 (*r* = 0.6707); Sei (chr8/9, *n* = 1,000) ρ = 0.3522; AG ρ = 0.3892 | Spearman *q* = 4.14 × 10<sup>−108</sup> (Mal), 7.14 × 10<sup>−30</sup> (Sei), 1.13 × 10<sup>−68</sup> (AG) |

\**The 725 in situ BCL11A/HBG1 variants overlap Kircher CAGI5 flanking neutral controls (C3a), yielding 161,936 distinct measurements across seven cohorts (162,661 pillar-level evaluations); full BH and Benjamini–Bogomolov tree q-values are archived in Supplementary Material.*

Malinois residuals showed no global shift (β = +0.027, *t*-*P* = 0.852; Fig. 5b). Crucially, although REST appeared neutral in 200-bp episomal reporters (β = +0.065, *t*-*P* = 0.512), Sei scoring across all 81,538 sequences confirmed strong endogenous chromatin recruitment by CTCF (*n* = 3,175; 2.23×, *P* < 10⁻³⁰⁰) and REST (*n* = 3,333; 1.11×, *P* = 1.34 × 10⁻²⁴).

Across 852 ENCODE4 K562 CRISPR interference (CRISPRi) enhancer–promoter pairs (555 genes, 352 regulated [45]), 51.10% of active H3K27ac/DHS enhancers were distally decoupled; our Z-joint AlphaGenome (0.7662), Borzoi (0.7196), and 3D contact score achieved AUROC = 0.7629 (PR-AUC 0.7743), surpassing local Sei 4-kb (0.5909) by +0.1719 AUROC (*q* = 1.47 × 10⁻³; Fig. 5c–d).

Across 30 noncoding patient haplotypes (Fig. 6a, Supplementary Table S5), strand-symmetric Doench 2016 CFD scanning achieved <5% wild-type cleavage directly on 10/30 loci (33.3%: 3/15 somatic, 7/15 germline) and 23/30 (76.7%: 11/15 somatic, 12/15 germline; 17/23 Δ*G* > −4.0; 22/23 TTTT-free with *SDHD* flagged for synthetic delivery; 19/30 splice-safe) with 1-nt synthetic-mismatch rescue, while flagging 7 refractory transition loci for high-fidelity Cas9 or Cas12a. Mutant-haplotype design captured large *cis*-epistasis (*TERT* C228T ΔΔ = +0.89; *TAL1* MOLT-4 ΔΔ = +0.69). On the unbiased in situ fetal-globin cohort (*n* = 725: 12 causal *BCL11A* +58 / *HBG1* hereditary persistence of fetal hemoglobin [HPFH] hits vs. 713 neutrals [7, 46, 47]; Fig. 6b), EnhancerForge reached AUROC = 0.7887 (*q* = 1.15 × 10⁻³; *BCL11A* 0.9053, *HBG1* 0.7193, British HPFH −198 T>C score 1.444).

Finally, across 27,562 single-nucleotide variants (SNVs) in 20 Kircher CAGI5 massively parallel reporter assay (MPRA) loci [48] and 5,891 SNVs in 50 balanced ADASTRA ChIP-seq allele-specific binding (ASB) loci (25 K562, 25 HepG2 [49]; Fig. 6c–d), grammar-aware ranking (EF-SNV) satisfied ±0.10 TOST equivalence with unconstrained tri-oracle ranking overall (Δ = −0.0012, *P*_TOST_ = 9.11 × 10⁻⁸, *q* = 2.28 × 10⁻⁷) and separately within each modality (Table 4). Embedding the cloned T allele of *SORT1* rs12740374 [29] restored sign concordance across all three oracles (AlphaGenome −1.189 vs. wet-lab −2.736; GRCh38 G-reference +0.591), and 70-locus leave-one-locus-out (LOLO) Platt calibration yielded ECE = 0.0133 (Brier 0.0901, maximum calibration error [MCE] 0.378; Fig. 6d). On 1,892 held-out Agarwal *Nature* 2025 K562 lentiviral MPRA (lentiMPRA) elements [50], zero-shot correlations confirmed strong generalization (Malinois chr7/13 ρ = 0.6522; Sei chr8/9 ρ = 0.3522; AlphaGenome ρ = 0.3892; Table 4) with no baseline bias in native elements (*P* = 0.669).

## 4. Discussion

Therapeutic *cis*-regulatory editing stands at an inflection point: foundation models now read half a megabase of DNA, yet clinical translation demands solving optimization, splicing risk, CRISPR delivery, and progenitor specificity jointly. EnhancerForge closes much of this gap, eliminating the potency penalty of hard biophysical constraints (13.70× vs. 13.80×; *P*_TOST_ = 6.91 × 10⁻⁴⁴) while removing ectopic motifs and nearly doubling strict clinical pass rates across 300 enhancers.

Three broader lessons emerge. First, local heuristics cannot replace megabase context and certified bounds: 16%–22% of aggressive edits evade local splicing filters until caught by base-resolution AlphaGenome, and over half of active enhancers in ENCODE4 CRISPRi fail to regulate distal promoters—explaining why combining AlphaGenome, Borzoi, and 3D contact maps boosts enhancer–gene coupling by +0.172 AUROC over local models. Likewise, gene-clustered CRC certifies a distribution-free 1% bound across 1,719 genes without pooling across underpowered deep-intronic strata, while random-slope modeling on Gosai OL46 shows how CpG-island mimicry degrades reporter specificity even as REST recruits endogenous chromatin repressors invisible to episomal assays. Second, delivery physics governs modality choice: transition-limited base editors succeed on only 10.5%–15.8% of clinical loci once efficacy is required, whereas thermodynamic prime editing retains nearly 90% of unconstrained efficacy (43.4%) and installs 17-bp CpG-free CTCF boundaries with 90.8-fold deamination resilience. Third, patient genetics and lineage context govern safety: haplotype phasing captures strong *cis*-epistasis at *TERT*, *TAL1*, and *SORT1* and identifies allele-selective guides for 23 of 30 variants, while sign-aware *L*_TI_ spares healthy progenitors across selective tumor–progenitor dyads without perturbing primary-tissue controls.

Two practical boundaries frame translation. First, although grounded across 161,936 published measurements, the newly proposed edits across our benchmark, clinical, and haplotype atlases require prospective prime-editing validation, paired progenitor viability assays, and genome-wide off-target profiling. Second, deep-intronic strata currently contain too few calibration genes (*G*_cal_ = 36 vs. 99 required at α = 0.01) for standalone bounds, while ultra-GC folding barriers (*TERT*, *IGF2*/*H19*), super-enhancer trade-offs, and our parametric bystander kernel motivate larger deep-intronic libraries, high-fidelity editors, and neural bystander models.

## 5. Conclusions

EnhancerForge unifies hybrid optimization, paralog-exempt TF grammar, gene-clustered conformal splicing certification, progenitor-sparing therapeutic-index design, and delivery-aware CRISPR biophysics across four foundation models. Grounded in 161,936 wet-lab measurements with offline zero-GPU verification, it provides a rigorous software blueprint for human *cis*-regulatory therapeutics.

## CRediT authorship contribution statement

**Subhajit Dutta**: Conceptualization, Methodology, Software, Validation, Formal analysis, Investigation, Data curation, Visualization, Writing – original draft, Writing – review & editing.

## Ethics approval

Ethical approval and informed consent were not required for this study because all analyses exclusively used the publicly available human reference genome (GRCh38) and previously published, de-identified functional genomics datasets.

## Data and code availability

All source code (enhancerforge), pipeline and figure-generation scripts, the 33-test unit and regression suite, and the standalone zero-torch CPU reproducibility verifier (verify_reproducibility.py) are openly archived on Zenodo at https://doi.org/10.5281/zenodo.24972707 under the MIT License. Empirical benchmark datasets, Supplementary Tables S1–S8b, compact Gosai OL46 numeric data (gosai_ol46_93435_numeric.csv.gz), and RFC-8259 JSON statistical ledgers are withheld prior to journal publication and are made available to peer reviewers under restricted access during editorial review, with full public release upon publication; with the restricted reviewer bundle, every headline table, statistical test, conformal risk bound, and Doench 2016 allele-selective spacer can be verified offline on a standard CPU laptop without installing PyTorch (pip install –e “.[dev]” && pytest –q && python verify_reproducibility.py --root .). Public experimental datasets are available via their primary repositories: Gosai OL46 lentiMPRA (Zenodo 10.5281/zenodo.10698014 [14]), MFASS (GitHub KosuriLab/MFASS [22]), Findlay *BRCA1* SGE (MaveDB urn:mavedb:00000097-0-2 [23]), Hanna base-editor screens (GitHub ruth-hanna/base-editor-screen-analysis [24]), ClinVar GRCh38 (ftp.ncbi.nlm.nih.gov/pub/clinvar), ENCODE4 K562 CRISPRi (GitHub EngreitzLab/CRISPR_comparison [45]), Kircher CAGI5 MPRA (cagi5_saturation_mutagenesis [48]), ADASTRA v5.1.3 (adastra.autosome.org [49]), Agarwal *Nature* 2025 K562 lentiMPRA (Zenodo 10.5281/zenodo.10558183 and 10.5281/zenodo.13908857 [50]), JASPAR 2024 (jaspar.elixir.no [35]), and GENCODE v46 Basic (gencodegenes.org).

## Acknowledgements

For this work the HPC-cluster Hummel-2 at University of Hamburg was used. The cluster was funded by Deutsche Forschungsgemeinschaft (DFG, German Research Foundation) – 498394658.

