## Supplementary file for "EnhancerForge: Grammar-constrained, conformal-certified, and CRISPR-deliverable engineering of human *cis*-regulatory elements"


**Author:** Subhajit Dutta (dsubhajit.edu@gmail.com; ORCID: 0000-0003-2390-7492)
**Affiliation:** University Medical Center Hamburg-Eppendorf (UKE), Martinistraße 52, 20246 Hamburg, Germany



**Code Archive (Zenodo):** https://doi.org/10.5281/zenodo.24972707


### Supplementary Note S1. Three-Stage Hybrid Solver Budget Accounting and Un-Pooled LOOO Protocol

Every optimizer in the multi-oracle enhancer benchmark runs under `OracleBudgetTracker` (`enhancerforge/optimizers.py`), enforcing an identical sequence-evaluation ceiling ($B = 2{,}400$ in Track A and Track B LOOO-Fold 1; $B = 600$ in Track B LOOO-Fold 2) and discrete Hamming edit distance ($1 \le k \le 5$). Across all 4,725 merged rows of `SuppTable_S1_looo_300enhancers_7methods.csv` (2,100 Track A + 1,575 LOOO-Fold 1 + 1,050 LOOO-Fold 2), 1,380 rows of `SuppTable_S2_factorial_ablation_2x5.csv`, and 2,595 rows of `pareto_k1to5_300enhancers.csv`, zero rows exceed $k = 5$, zero rows exceed their evaluation budget, and zero numeric NaN values occur. All 300 enhancers were annotated against `gencode.v46.basic.annotation.gtf.gz` (102 minus-strand, 85 plus-strand, 34 dual-strand, and 79 untranscribed intergenic elements).

#### S1.1 Exact evaluation allocation of EnhancerForge ($B = 2{,}400$)

1. **Wild-type baseline (1 evaluation):** Establishes baseline chromatin activity and specificity inside the native GRCh38 4-kb/16-kb flanking sequence.

2. **Stage 1 — Exhaustive $k = 1$ mutagenesis scan (600 evaluations):** Evaluates all $3L = 600$ single-nucleotide substitutions across the 200-bp enhancer core (`batch_size = 150`), constructing a wild-type activator protection mask and standardized position-by-allele gain tensor.

3. **Stage 2 — Hard top-$k$ straight-through simplex projection (960 evaluations = 16 chains × 60 iterations):** Initialized from Stage 1 gains ($z_{\mathrm{WT}} = +5.2$, learning rate 0.35, annealed Gumbel exploration $\sigma_t = 0.90 \times (1 - t/60) \to 0$), optimizing a quadratic Augmented Lagrangian over `DifferentiableGrammarEngine` (96 JASPAR 2024 PWMs [35, 36], paralog-exempt off-lineage grammar, 10.5-bp helical phase [2]) and `MaxEntSpliceShield` [25].

4. **Stage 3 — Parallel-tempering memetic MCMC (839 evaluations = 59 × 14 + 13):** Refines Stage 1/2 Pareto elites across $k \in \{2, 3, 4, 5\}$ using discrete proposals pre-screened by `MotifScanner.is_grammar_clean` and `MaxEntSpliceShield` prior to neural oracle queries, archiving the $k = 1–5$ Pareto frontier (`pareto_k1to5_300enhancers.csv`).

#### S1.2 Un-pooled Track B LOOO design and AlphaGenome-free Fold-2 metric

- **LOOO-Fold 1 ($n = 225$: 75 K562, 75 HepG2, 75 SK-N-SH; $B = 2{,}400$):** Optimizes a standardized lower-confidence-bound (LCB) composite over Sei 4-kb and Malinois 600-bp, evaluated out-of-sample on untouched AlphaGenome 131-kb (official Google DeepMind metadata) and Borzoi/Flashzoi 524-kb.
- **LOOO-Fold 2 ($n = 150$: 75 GM12878, 25 K562, 25 HepG2, 25 SK-N-SH; $B = 600$):** Optimizes a standardized LCB over Sei 4-kb and AlphaGenome 16-kb. Because AlphaGenome is in-loop,

primary held-out evaluation uses the strictly AlphaGenome-free and MaxEnt-free criterion (`ext_pass_fold2_heldout`: untouched Borzoi 524-kb gain $\geq 1.25\times$, Vierstra archetype conservation, and held-out Sei neural CTCF/Polycomb ChIP ceilings); grammar- and Tier-1 splice-gated pass is archived separately (`strict_fold2_heldout_pass`).

### Supplementary Note S2. Exact Gene-Clustered Split Conformal Risk Control (Theorem 1 Audit)

Because splicing variants inside the same gene share local exon-definition and spliceosome context, variant-level splits violate exchangeability. In EnhancerForge:

1. All 2,185/2,185 MFASS Ensembl exon identifiers (`ENSE...`) map to canonical GENCODE v46 HGNC gene symbols (1,595 unique genes in `mfass_exon_to_hgnc_gene_map.json`, zero unmapped exon IDs).

2. All 76 Hanna base-editing *BRCA1*/*BRCA2* variants [24] receive exact GENCODE v46 canonical exon-boundary distances (1–35 bp, median 3 bp, 15 unique distances).

3. Combining MFASS (27,733 [22]), Findlay *BRCA1* SGE (3,893 [23]), and 710 additional variants (76 Hanna BE [24] + 634 Ensembl-VEP-verified ClinVar deep-intronic variants) yields 32,336 raw records; exact genomic deduplication on `(chrom, pos_hg38_1based, ref, alt)` removes 32 cross-cohort duplicates, leaving **32,304 unique human splicing variants across 1,719 GENCODE v46 HGNC genes**.

4. Genes are split 50/50 at the HGNC gene-cluster level ($G_{\text{cal}} = 860$ calibration genes, $n = 13{,}775$ variants; $G_{\text{test}} = 859$ held-out test genes, $n = 18{,}529$ variants, 886 splice-disrupting variants; zero shared genes or variants).

5. Defining bounded per-gene false-negative loss $L_g(\tau) = (1/|V_g|) \sum_{i \in V_g} \mathbf{1}[y_i = 1 \wedge s_i < \tau] \in [0, 1]$, Conformal Risk Control [38] under hierarchical cluster exchangeability [39] certifies that the largest threshold $\hat{\tau}$ satisfying $(\sum L_g(\tau) + 1)/(G_{\text{cal}} + 1) \leq \alpha$ controls expected held-out gene-averaged marginal false-negative risk at $\leq \alpha$ whenever $G_{\text{cal}} \geq \lceil 1/\alpha \rceil - 1 = 99$ (for $\alpha = 0.01$). The pre-specified operational ceiling 0.070 preserves Theorem 1 and is inactive globally ($\hat{\tau}_{\text{global}} = 0.05585$).

6. **Empirical verification and per-stratum diagnostics:**

- **Global certified threshold:** $\hat{\tau}_{\text{global}} = 0.05584553$ (calibration bound $0.00990 \leq 0.01$). Held-out gene-averaged FN = 0.654% (95% CI [0.344%, 1.051%]), variant-level FN = 0.653% (95% CI [0.363%, 0.897%]), sensitivity = 86.34%, specificity = 79.15%, AUROC = 0.9096, PR-AUC = 0.6070, Platt ECE = 0.0077.
- **500-split random HGNC gene verification:** Mean held-out gene-averaged FN = 0.875% $\leq$ 1.00%, median $\hat{\tau} = 0.0635$ (IQR 0.0566–0.0687).
- **Per-stratum feasibility:** Junction-proximal loss ($G_{\text{cal}} = 778$, held-out gene FN 0.49% [0.28%–0.73%]) and junction-proximal gain ($G_{\text{cal}} = 769$, 0.34% [0.17%–0.53%], capped at 0.070) are standalone feasible; deep-intronic loss ($G_{\text{cal}} = 36 < 99$, 5 calibration positives, held-out gene FN 5.00% [0.00%–12.50%]) and deep-intronic gain ($G_{\text{cal}} = 36 < 99$, 13 calibration positives, held-out gene FN 2.08% [0.00%–6.25%]) are flagged standalone infeasible and inherit $\hat{\tau}_{\text{global}} = 0.05585$ without cross-stratum positive pooling.

### Supplementary Note S3. Clinical Atlas, 3D CTCF Boundaries, and CRISPR Biophysics

1. **Zero GENCODE v46 CDS overlap (0/76) and selective-TI stratification:** Every interval in `PANCANCER_76_LOCI_HG38` (42 Cohort I reactivation, 28 Cohort II attenuation, 6 intergenic 3D

boundaries) has 0 bp GENCODE v46 Basic CDS overlap. Cohort II separates 22 selective tumor-versus-progenitor attenuation loci (20 pan-cancer plus *BCL11A* +58/+55 erythroid) from 6 primary-tissue monogenic controls (*APOC3*, *PCSK9*, *ANGPTL3*, *LPA*, *TTR*, *SNCA*).

2. **Untranscribed intergenic 3D TAD boundaries (6 loci):** All 6 boundary loci (*TAL1*/*STIL*, *LMO2*/*CAPRIN1*, *MYC*/*PVT1*, *IGF2*/*H19*, *NOTCH1*, *CCND1*) lie strictly in untranscribed intergenic regions containing verified endogenous JASPAR MA0139.2 CTCF anchors (6/6 conformal splice-safe). Restoration inserts the 17-bp CpG-free, GT-free CTCF core (TGGCCAGCAGGGGGCAG / CTGCCCCCTGCTGGCCA) via `design_insertion_epegrna` (14.87× median CTCF gain; +0.1305 median normalized insulation $-\Delta\log_2[\text{Cross/Within}]$), compared against an unmethylated canonical CpG-containing Hashimoto CTCF control [34] (TGGCCGCCAGGGGGCGC, MA0139.2 = 12.99, +0.1437 median) and its insert-only CG → TG deaminated counterpart (+0.0014 median; 100.0× collapse and 90.8× CpG-free advantage). Five of six boundaries pass full clinical certification; GC-rich *IGF2*/*H19* ($\Delta G = -8.9$ kcal/mol) is rejected under multi-hairpin Nussinov DP.

3. **Base-editing bystander auditing and prime-editing thermodynamics:** Base editing (ABE8e, ABE9-narrow, TadCBE, dual-BE) audits ≥95% realized bystander allele mass (1–2 sgRNAs, >100 bp opposite-strand D10A nick guard) via a parametric BE-Hive-inspired R-loop independence kernel [26]. Prime editing computes PBS RNA–DNA hybrid $T_m$ using Sugimoto et al. nearest-neighbor thermodynamics with monovalent salt correction [28] (strictly certifying $T_m \in [30, 46]$ °C, target 35–42 °C), multi-hairpin Nussinov DP folding [27] (certifying $\Delta G > -4.0$ kcal/mol), zero TTTT terminators (0/75 valid guides; ultra-GC *TERT* glioblastoma promoter flagged refractory), and opposite-strand 15–100 bp PE3b nicking.

4. **Strand-symmetric verbatim Doench 2016 CFD (30 phased haplotypes):** Includes the validated breast-cancer 11q13 PRE2 noncoding *cis*-regulatory silencer risk variant *CCND1* rs75915166 [31] (0 CDS mutations across all 30 haplotypes) and evaluates strand-symmetric verbatim Doench 2016 240 × 16 CFD [32] at strict <5% wild-type cleavage: Tier 1 (direct 0-mismatch) = 10/30 (33.3%: 3/15 PCAWG, 7/15 GWAS); Tier 2 (+1-nt synthetic-mismatch rescue) = 23/30 (76.7%: 11/15 PCAWG, 12/15 GWAS; 23/23 locked spacers; 17/23 strict $\Delta G > -4.0$; *SDHD* promoter ETS2 flagged for 3′-extension TTTT requiring synthetic RNP/Pol II delivery); refractory = 7/30 (23.3%: *PLEKHS1* G>A and C>T, *DPH3*, *ADGRG6* C>T, *MYC* 8q24 rs11986220, *IRF4* rs12203592, and *FOXE1* rs965513).

### Supplementary Note S4. Index of Supplementary Data Tables (Restricted Peer-Review Package; Public Upon Publication)

| File Name | Size / Rows | Description |
|---|---:|---|
| `SuppTable_S1_looo_300enhancers_7methods.csv` | 4,725 rows (11.5 MB) | Complete Track A (2,100), Track B LOOO-1 (1,575), and Track B LOOO-2 (1,050) 7-method matched-budget benchmark with official-metadata AlphaGenome 131-kb, Borzoi 524-kb, AlphaGenome-free `ext_pass_fold2_heldout`, 52-archetype Vierstra LCO, 400 neural ChIP tracks, and bidirectional conformal splicing. |

| File Name | Size / Rows | Description |
| --- | ---: | --- |
| `SuppTable_S2_factorial_ablation_2x5.csv` | 1,380 rows (3.4 MB) | Cumulative $2 \times 5$ factorial ablation ($N = 138$ enhancers × 5 configurations × paired ungated/hard-gated arms). |
| `SuppTable_S3_behive_bystander_and_epegrna_pareto.csv` | 2,021 rows (385 KB) | Per-locus discrete CRISPR Pareto archives ($k = 1–5$ plus 6 17-bp boundary insertions) across 76 noncoding clinical loci and 6 modalities. |
| `SuppTable_S4_76loci_clinical_ti_atlas.csv` | 456 rows (1.1 MB) | Complete 76-locus × 6-modality clinical atlas with 22 selective-TI vs. 6 primary-tissue $L_{\mathrm{TI}}$ controls, strict PBS $T_{\mathrm{m}}/\Delta G$ certification, and 6 intergenic 3D boundary restorations. |
| `SuppTable_S5_30haplotypes_allele_selective.csv` | 30 rows (18 KB) | Thirty noncoding phased PCAWG (15) and GWAS (15, incl. *CCND1* rs75915166) haplotypes with strand-symmetric verbatim Doench 2016 CFD, multi-hairpin $\Delta G$, TTTT flags, and conformal splicing audit. |
| `SuppTable_S6_gosai_ol46_mixedlm.csv` | 24 strata (9 KB) | De-confounded Gosai OL46 (93,435 real float32 Sei + Malinois) per-stratum pass rates, specificity gaps, residuals, and Sei CTCF/REST chromatin medians. |
| `gosai_ol46_93435_numeric.csv.gz` | 93,435 rows (18.1 MB) | Compact numeric dataset enabling live CPU recomputation of Gosai OL46 CMH OR, Woolf $Q$, Exchangeable GEE, and Sei CTCF/REST chromatin enrichment. |
| `SuppTable_S7_conformal_mfass_brca1sge.csv` | 32,304 rows (7.0 MB) | Complete deduplicated splicing benchmark (1,719 GENCODE v46 HGNC genes, exact Hanna *BRCA1*/*BRCA2* junction distances) with construct+hg38 AlphaGenome 1-bp, hg38-only AlphaGenome, MaxEntSpliceShield, and Sei control scores. |
| `SuppTable_S8a_encode4_crispri_852pairs.csv` | 852 rows (151 KB) | Standalone ENCODE4 K562 CRISPRi enhancer–promoter coupling table (555 genes) with AlphaGenome 131-kb + 3D, crop-bounded Borzoi 524-kb, and local Sei 4-kb. |
| `SuppTable_S8b_phased_mpra_and_adastra.csv` | 420 rows (60 KB) | Modality-stratified per-locus Top-10 tri-oracle benchmarks across 20 Kircher CAGI5 MPRA loci (27,562 SNVs) and 50 balanced held-out ADASTRA ChIP-ASB loci (25 K562 / 25 HepG2, 5,891 SNVs across 44 distinct 1-Mb bins). |

| **File Name** | **Size / Rows** | **Description** |
| --- | ---: | --- |
| `pareto_k1to5_300enhancers.csv` | 2,595 rows (2.4 MB) | Complete $k = 1–5$ Pareto trajectories across Track A ($N = 300$) and Track B LOOO-1 ($n = 225$). |
| `insitu_bcl11a_hbg1_scored.csv` | 725 rows (200 KB) | Unbiased in situ *BCL11A* +58 (605) and *HBG1* HPFH (120) perturbation cohort (12 causal fetal-globin alleles + 713 neutral SNVs). |
| `agarwal2025_lentimpra_scored.csv` | 1,892 rows (759 KB) | Strictly held-out Agarwal *Nature* 2025 K562 lentiMPRA elements (892 on Malinois chr7/13; 1,000 on Sei chr8/9). |
| RFC-8259 JSON statistical ledgers (`*.json`) | 6 JSON files | Complete hierarchical MixedLM, Exchangeable GEE, CMH/Woolf, cluster Clopper–Pearson, TOST, 500-split MC CRC, 10-bin LOLO calibration, DeepMind track mappings, and global/two-stage BH-FDR outputs. |

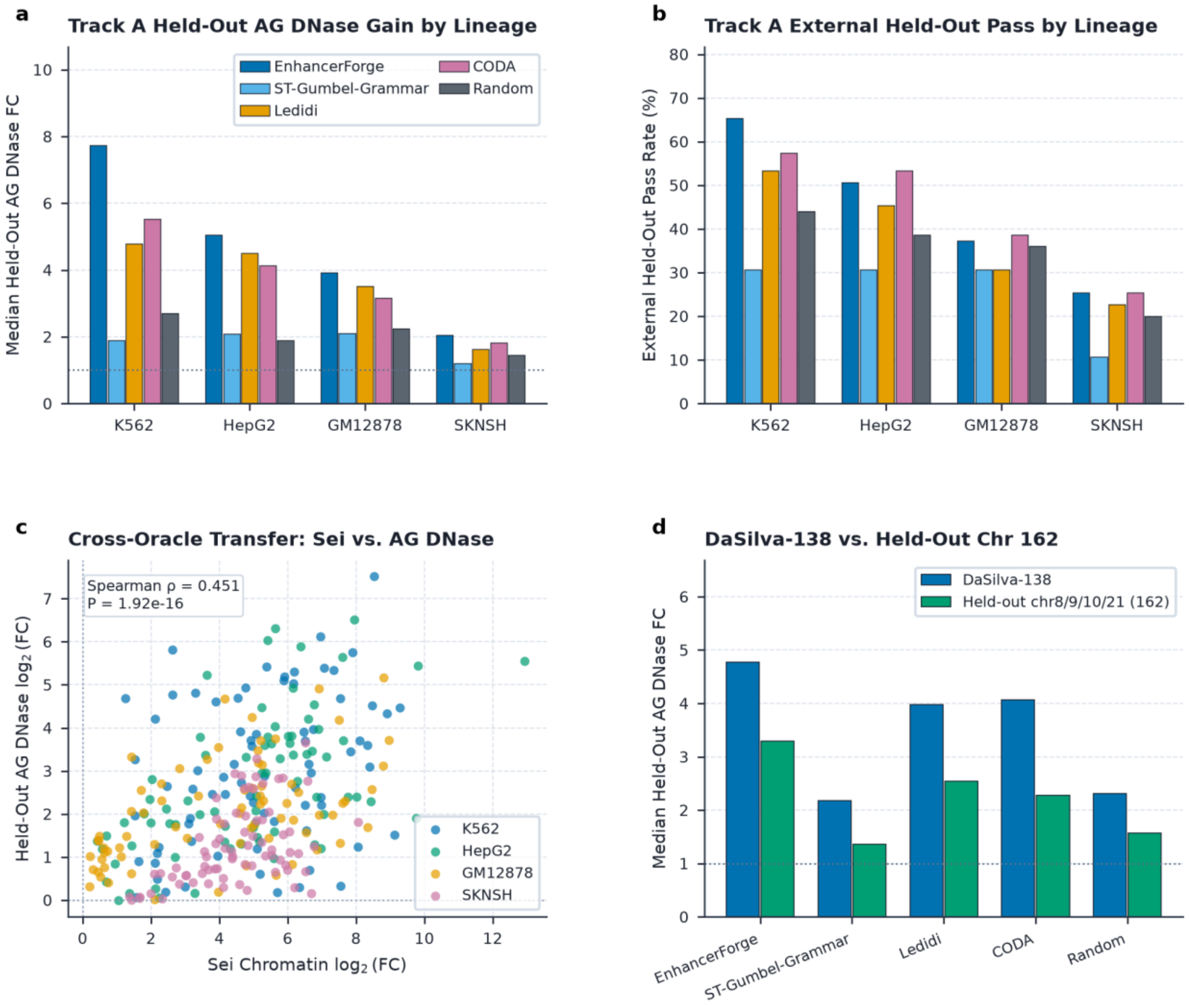



**Supplementary Fig. S1.** Lineage stratification and cohort generalization on Track A ($N = 300$). (a) Median held-out AlphaGenome 131-kb DNase fold change across all four human lineages (K562, HepG2, GM12878, SK-N-SH; $n = 75$ each). (b) External held-out safety pass rate (%) stratified by lineage. (c) Cross-oracle transfer scatter between guiding Sei chromatin $\log_2(\text{FC})$ and untouched AlphaGenome 131-kb DNase $\log_2(\text{FC})$ for EnhancerForge (Spearman $\rho = 0.451$, $P = 1.92 \times 10^{-16}$). (d) Generalization parity between the 138 reference benchmark loci and 162 held-out test-chromosome enhancers (chr8, chr9, chr10, chr21).

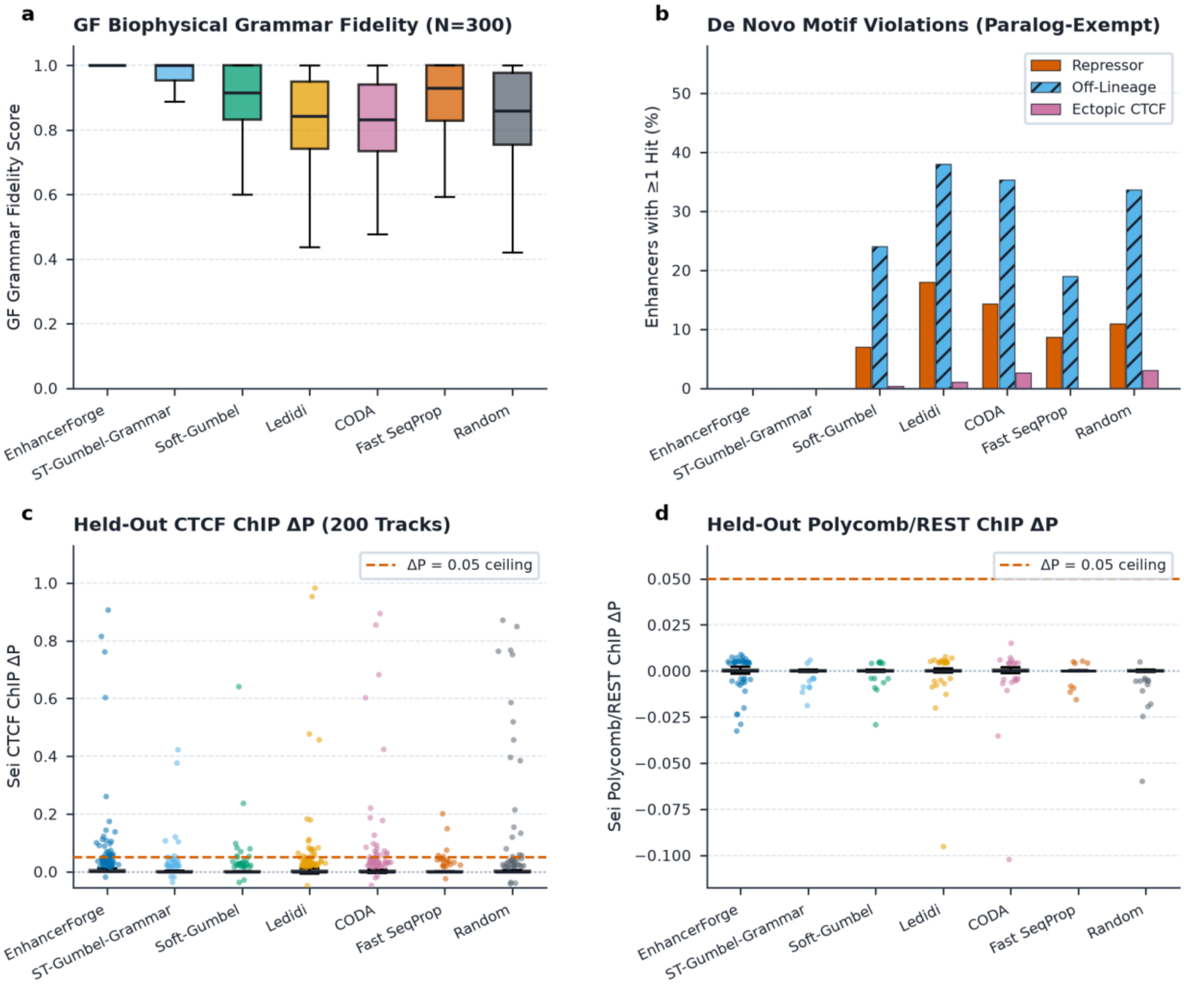



**Supplementary Fig. S2.** Biophysical grammar fidelity (GF) and 400-track neural ChIP safety distributions on Track A ($N = 300$). (a) Full [0, 1] scale GF distributions across all seven methods (EnhancerForge mean 0.991 vs. Ledidi 0.828, CODA 0.824). (b) Percentage of enhancers acquiring ≥1 de novo repressor, paralog-exempt off-lineage activator, or ectopic CTCF motif (EnhancerForge 0.0% vs. Ledidi 47.7%, CODA 45.3%, Random 41.3%). (c) Held-out Sei 200-track CTCF ChIP $\Delta P$ relative to the 0.05 ceiling. (d) Held-out Sei 200-track Polycomb/REST ChIP $\Delta P$ showing 0.0% ceiling violations across all methods.

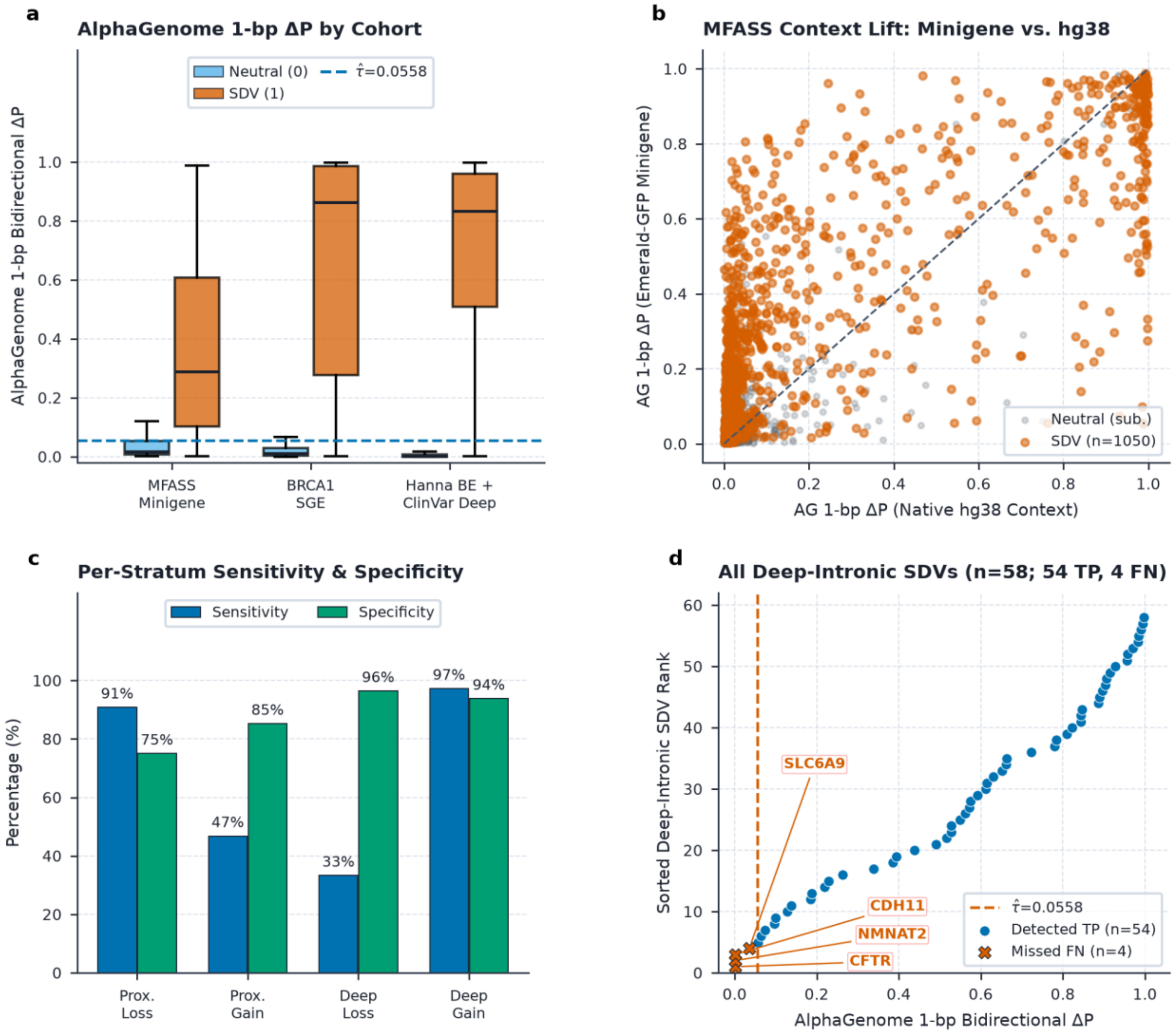


**Supplementary Fig. S3.** Cohort-level splicing distributions and per-stratum diagnostics ($n = 32,304$ unique variants, 1,719 HGNC genes). (a) AlphaGenome 1-bp bidirectional $\Delta P$ for neutral versus splice-disrupting variants across MFASS, Findlay *BRCA1* SGE, and Hanna BE + ClinVar deep-intronic cohorts relative to $\hat{\tau}_{\text{global}} = 0.0558$. (b) MFASS Emerald-GFP minigene versus native GRCh38 context lift across 1,050 MFASS splice-disrupting variants. (c) Held-out per-stratum sensitivity and specificity across all four splicing strata. (d) Complete rank distribution of all 58 deep-intronic (>200 bp) splice-disrupting variants (54 true positives above $\hat{\tau}_{\text{global}}$; all 4 missed genes labeled: *CFTR*, *CDH11*, *NMNAT2*, *SLC6A9*).

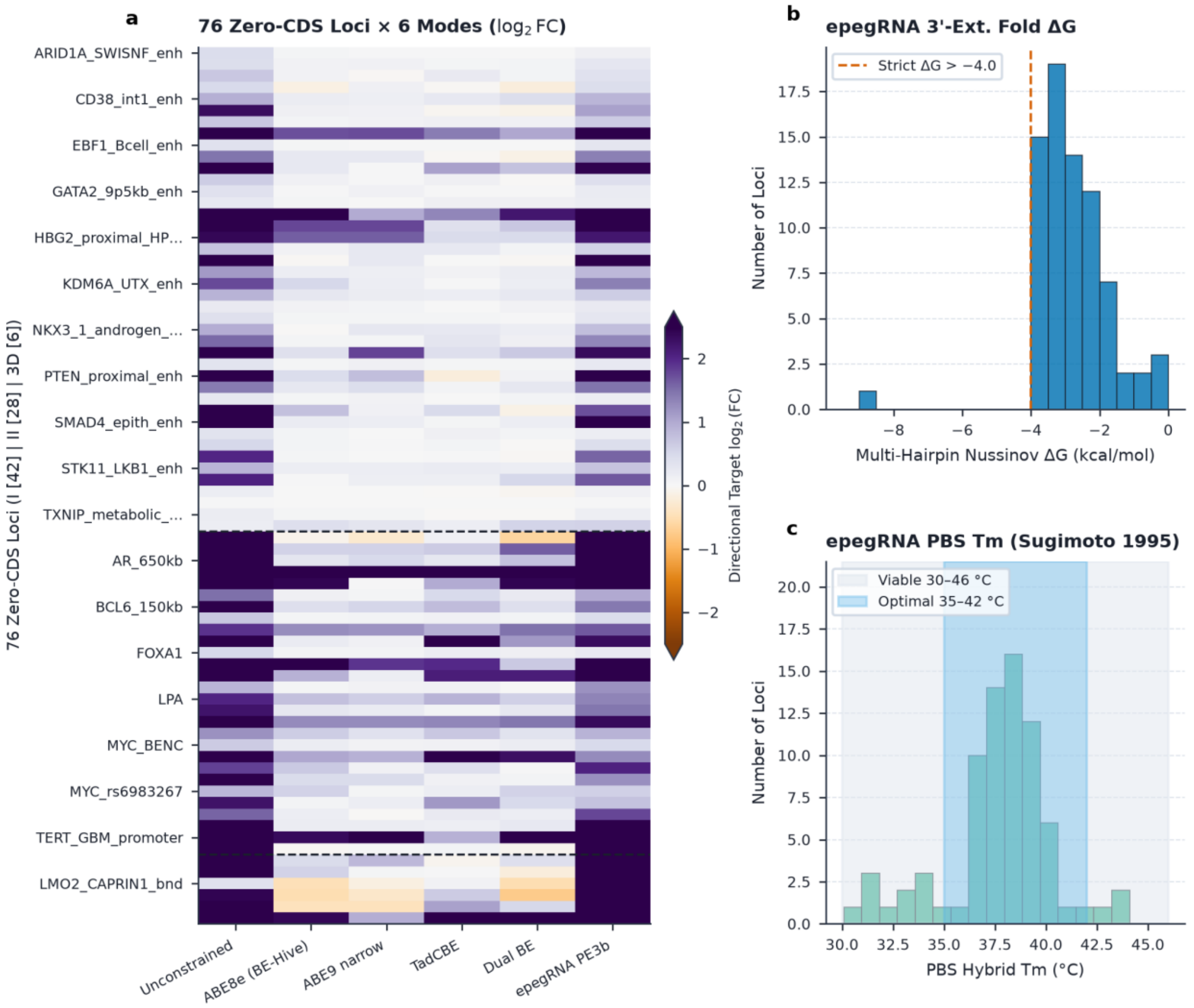



**Supplementary Fig. S4.** Complete 76-locus noncoding clinical atlas and prime-editing guide thermodynamics. (a) Colorblind-safe diverging PuOr heatmap (76 loci ordered Cohort I [42] → Cohort II [28] → 3D boundaries [6]) showing directional target $\log_2$(FC) across all six CRISPR modalities. (b) Multi-hairpin Nussinov DP 3′-extension folding free energy ($\Delta G$, median −3.00 kcal/mol) across 75 designed epegRNA PE3b guides relative to the −4.0 kcal/mol threshold (highlighting ultra-GC *IGF2*/*H19* at −8.9 kcal/mol). (c) Sugimoto RNA–DNA PBS hybrid melting temperatures ($T_m$, median 38.08 °C, IQR 36.91–39.16 °C, 0/75 TTTT terminators) relative to viable (30–46 °C) and optimal (35–42 °C) windows.

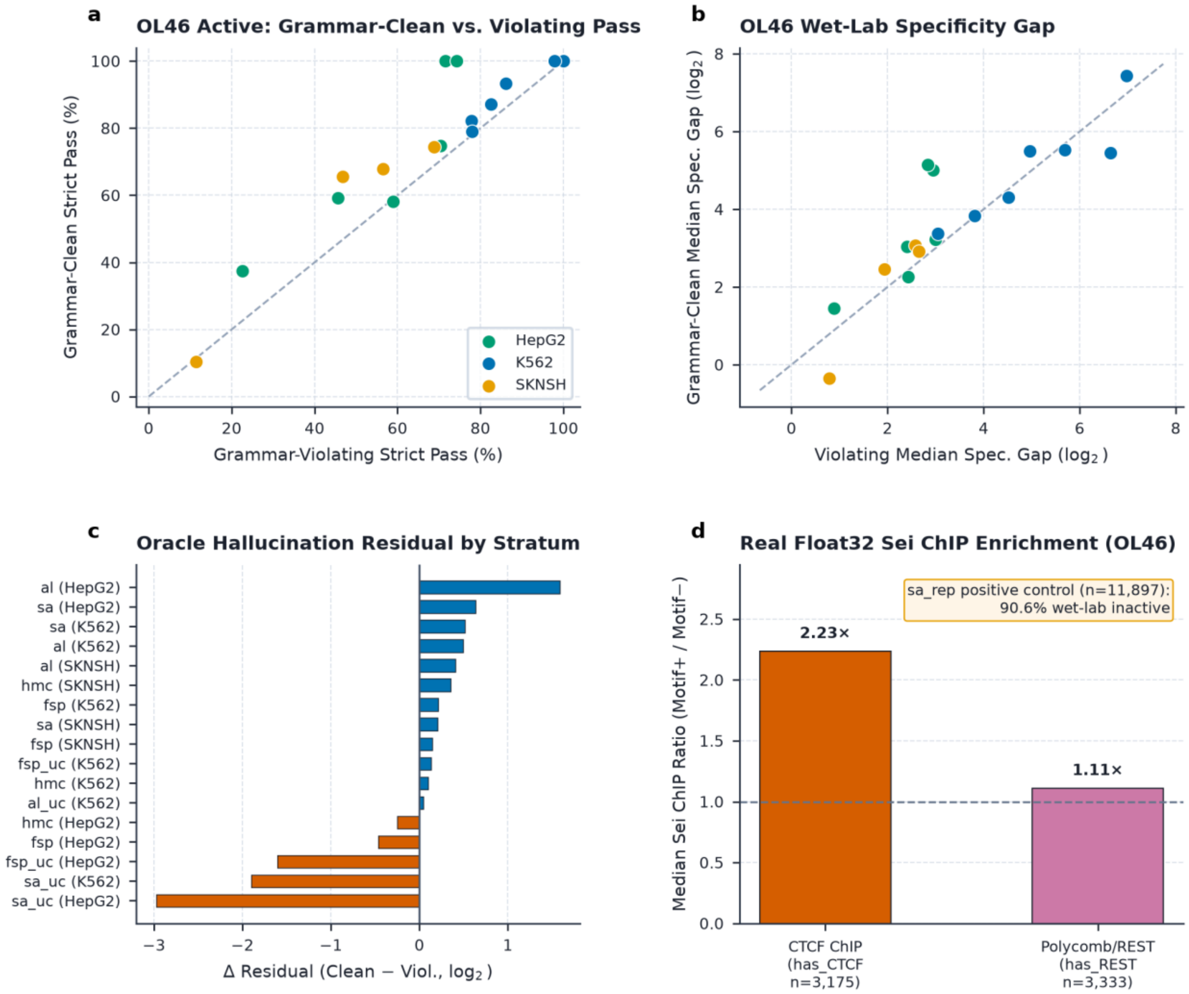


**Supplementary Fig. S5.** De-confounded Gosai OL46 synthetic enhancer validation (93,435 elements, float32 Sei + Malinois). (a) Paired grammar-clean versus violating strict pass rates across all 17 active strata (13/17 positive). (b) Wet-lab median specificity gap ($\log_2$) comparing grammar-clean versus violating elements (12/17 positive). (c) Per-stratum prediction residual difference (Clean minus Violating, $\log_2$), illustrating inter-algorithm slope heterogeneity. (d) Sei chromatin ChIP enrichment confirming 2.23× median CTCF recruitment ($n = 3,175$, $P < 10^{-300}$) and 1.11× Polycomb/REST recruitment ($n = 3,333$, $P = 1.34 \times 10^{-24}$), alongside repressor positive-control inactivation ($n = 11,897$, 90.6% wet-lab inactive).

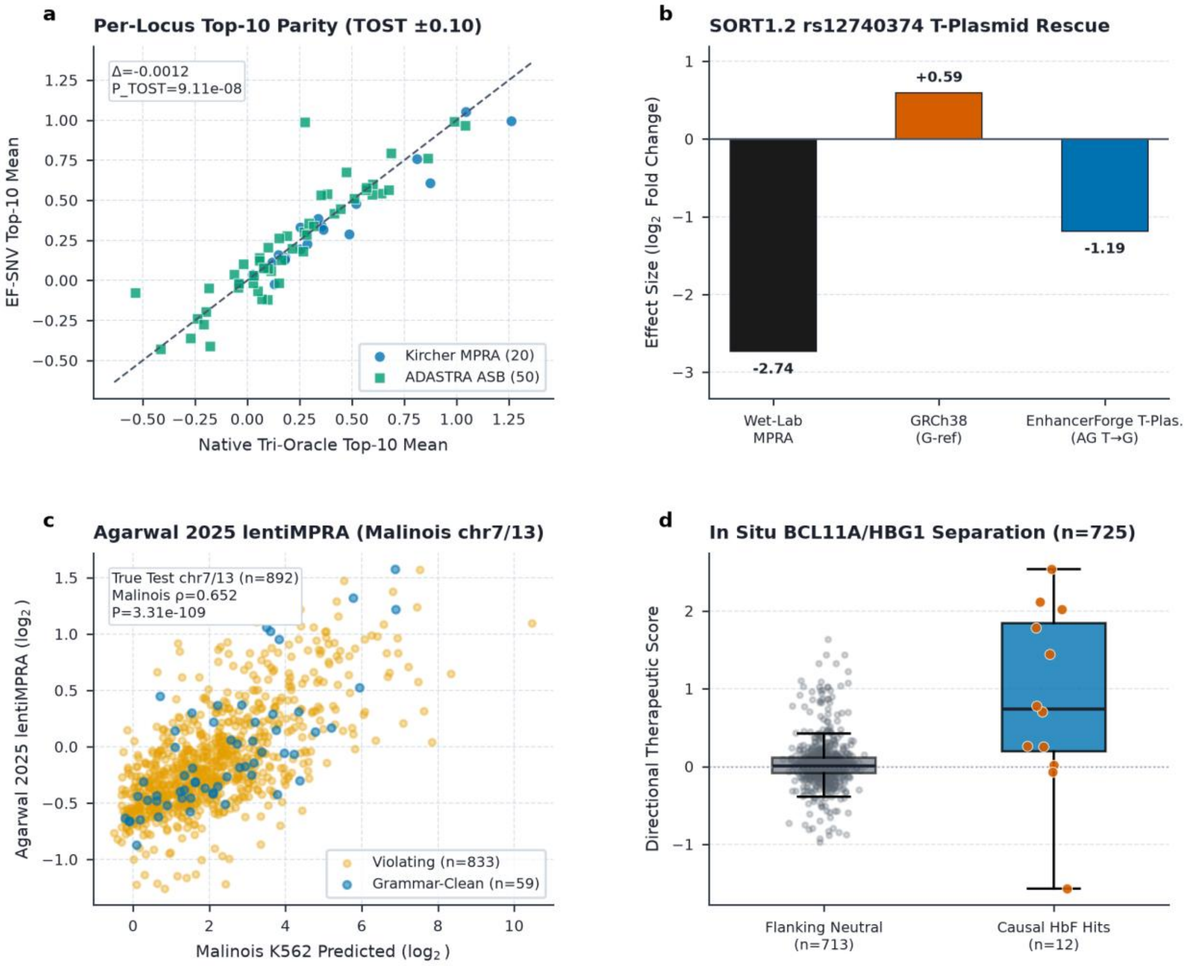


**Supplementary Fig. S6.** Multi-cohort wet-lab validation across Kircher MPRA, balanced ADASTRA ChIP-ASB, held-out Agarwal *Nature* 2025 lentiMPRA, and unbiased in situ *BCL11A*/*HBG1*. (a) Per-locus Top-10 mean wet-lab parity between EF-SNV and unconstrained tri-oracle across 20 Kircher MPRA and 50 balanced ADASTRA loci ($\Delta = -0.0012$, $P_{\text{TOST}} = 9.11 \times 10^{-8}$). (b) Native cloned T-plasmid haplotype rescue of *SORT1* rs12740374 restoring sign concordance (AlphaGenome −1.19 vs. wet-lab −2.74) relative to inverted GRCh38 G-reference (+0.59). (c) Zero-shot prediction on 892 Malinois held-out chr7/13 Agarwal *Nature* 2025 K562 lentiMPRA elements (Spearman $\rho = 0.652$, $P = 3.31 \times 10^{-109}$). (d) Directional therapeutic score separation on the unbiased in situ *BCL11A* +58 / *HBG1* cohort (12 causal hits vs. 713 flanking neutrals, $n = 725$, AUROC = 0.789, Mann–Whitney $P = 5.98 \times 10^{-4}$).
